# A global atlas of soil archaea

**DOI:** 10.64898/2026.12.16.774132

**Authors:** Caiyu Lu, Jian-Yu Jiao, Tadeo Sáez-Sandino, Yiling Wang, Kankan Zhao, Ran Xue, Luyao Zhang, Luotian Lu, Xiaofei Lv, Wenjun Li, Xingmei Liu, Jiabao Zhang, Yong-Guan Zhu, Lin-Xing Chen, Manuel Delgado-Baquerizo, Bin Ma, Jianming Xu

**Affiliations:** State Key Laboratory of Soil Pollution Control and Safety, Zhejiang University, Hangzhou, 310058, China; ZJU-Hangzhou Global Scientific and Technological Innovation Center, Zhejiang University, Hangzhou 311215, China; Zhejiang Provincial Key Laboratory of Agricultural Resources and Environment, College of Environmental and Resource Science, Zhejiang University, Hangzhou, 310058, China; State Key Laboratory of Biocontrol, Guangdong Provincial Key Laboratory of Plant Stress Biology and Innovation Center for Evolutionary Synthetic Biology, School of Life Sciences, Sun Yat-Sen University, Guangzhou, 510275, China; Hawkesbury Institute for the Environment, Western Sydney University, Penrith, New South Wales, Australia; School of GeoSciences, University of Edinburgh, Edinburgh, United Kingdom; Department of Pediatrics, University of California, San Diego, La Jolla, California, USA; College of Grassland Science and Technology, Sichuan Agricultural University, Chengdu, Sichuan, 611130, China; Department of Environmental Engineering, China Jiliang University, Hangzhou 310018, China; State Key Laboratory of Soil and Sustainable Agriculture, Institute of Soil Science, Chinese Academy of Sciences, Nanjing 210008, China; Research Center for Eco-environmental Sciences, Chinese Academy of Sciences, Beijing 100085, China; State Key Laboratory of Advanced Environmental Technology, School of Environment, University of Science and Technology of China, Hefei, 230026, China; Laboratorio de Biodiversidad y Funcionamiento Ecosistémico, Instituto de Recursos Naturales y Agrobiología de Sevilla (IRNAS), Consejo Superior de Investigaciones Científicas (CSIC), Sevilla, Spain

**Author notes:** Corresponding author: Lin-Xing Chen, Manuel Delgado-Baquerizo, Bin Ma, Jianming Xu. These authors contributed equally to this work: Caiyu Lu, Jian-Yu Jiao, Tadeo Sáez-Sandino.

## Abstract

Archaea remains the most understudied domain of life, and their ecology and global-scale contributions to soil biogeochemical cycles remain poorly understood. Here, we construct the first global atlas of the structure and function of soil archaea by recovering 4,128 metagenome-assembled genomes, expanding known archaeal genomic diversity by 24.6%. Integrating metagenomic, metatranscriptomic and machine learning techniques, we mapped the global distribution of main archaeal lineages and chart their metabolic potential, revealing widespread modular and mixotrophic carbon-fixation strategies within distinct archaeal groups. We reveal soil archaeal metabolic potential self-organizes into broad functional assemblages structured primarily by soil physicochemical properties and climate. Our study expands understanding of soil archaeal diversity and function, providing insights essential for the conservation of these important organisms and understanding their biogeochemical impact in soils worldwide.

## Main

Soil archaea, once considered extremophiles(*1–3*), are now known to be ubiquitous and to drive critical biogeochemical cycles, including ammonia oxidation(*4*), methanogenesis(*5*, *6*), and anaerobic methane oxidation(*7*, *8*). Yet, compared to bacteria and eukaryotes(*9*, *10*), plants(*11*), animals(*12*) and other microorganisms(*13*, *14*), knowledge of their diversity, ecology and function remain the least explored domain of life. Current understanding of their global diversity and ecological function has relied heavily on 16S rRNA gene amplicon surveys(*15–17*), which offer coarse phylogenetic resolution and negligible functional insight. Advancing our resolution of archaeal biogeography is essential for evaluating their contributions to terrestrial ecosystem functioning.

This knowledge gap is particularly concerning because human activities are driving widespread soil biotic homogenization(*18–20*), but the consequences for soil archaea remain largely unknown. This is compounded by the fact that the vast majority of soil archaeal lineages remain uncultivated, obscuring their metabolic repertoires and regional distributions at the macroecological scale(*21*, *22*). Although cultivation-independent methods have advanced microbial ecology(*23*, *24*), resolving how soil archaea respond to these anthropogenic pressures is essential for predicting the trajectory of soil biogeochemistry(*25*).

In this work, we report the first global atlas of soil archaea by constructing a comprehensive genome catalogue across different soil ecosystems. Integrating metagenomic and metatranscriptomic datasets, we unveil the metabolic potential of archaeal microbes in soil and verify the transcriptional potential of key biogeochemical genes. Furthermore, we delineate co-occurring archaeal genomes and link their geographic distributions to fine-grained environmental metadata, thereby elucidating the understanding of the factors driving soil archaeal biogeography. We clarify the responses of soil archaeal taxon-function relationships under intensive agriculture; specifically, projections reveal that soil archaeal functional diversity is bound to decline, particularly in agroecosystems.

### Genome recovery and novel lineage identification of soil archaea

We conducted a large-scale metagenomic reconstruction across 3,621 global surface soil samples (Fig. 1A, fig. S1A, data S1), yielding 4,128 medium-to-high-quality archaeal metagenome-assembled genomes (MAGs) from 1,322 samples (36.5% of 3,617 analyzed samples). Among the retained soil MAGs, 721 had CheckM2 estimates of >90% completeness and <5% contamination(*26*). Comparison against the GTDB database (v214) identified 1,090 previously undescribed species-level genomes (<95% average nucleotide similarity) (see Methods), expanding the known soil archaeal genomic diversity by 24.6% (Fig. 1B, data S2 and data S3). This dataset refines archaeal phylogeny and provides a comprehensive genome-resolved foundation for understanding their functional roles in soil microbiomes.

**Fig. 1.**
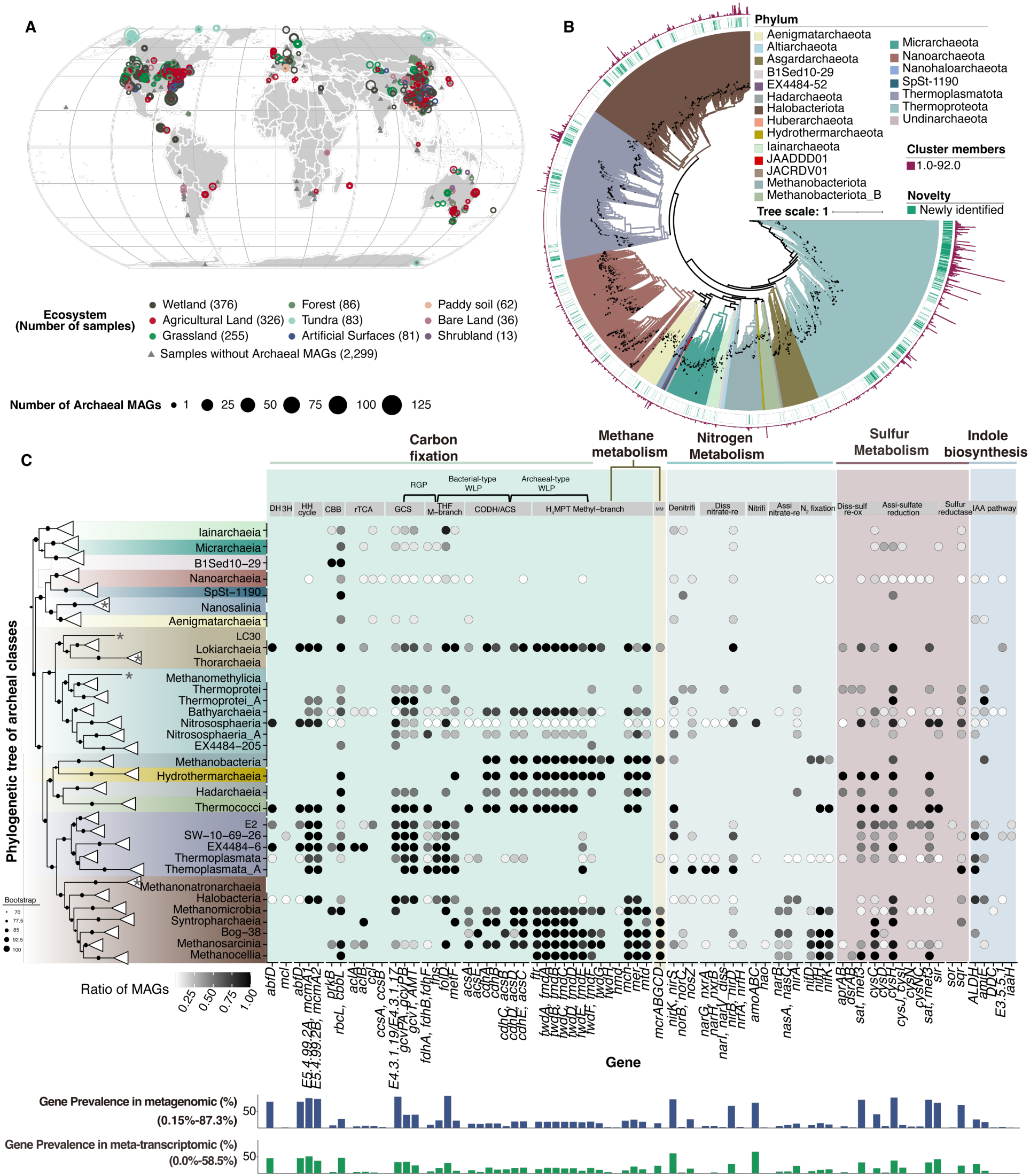
Diversity and functional landscape of newly identified archaeal lineages across global soil. (**A**) Global distribution of soil metagenomic samples analyzed in this study. Samples with archaeal MAGs are shown as circles, while those without archaeal MAGs are shown as grey triangles. Colored circles indicate nine different ecosystems. (**B**) Phylogenetic diversity of soil archaeal genomes. A maximum-likelihood phylogenetic tree of MAGs from this study and publicly available genomes, based on the concatenated protein sequences of 53 archaeal marker genes. The green strips indicate archaeal species newly identified in this study. (**C**) Key functional gene expansion of the newly identified archaeal lineages at the class level. Ratio of MAGs indicates the proportion of genomes that possess the functional gene within the corresponding class. The phylogenetic tree includes 1,645 functional representative soil archaeal MAGs (see Methods). Colors on branches indicate 33 archaeal classes, and those with the same color are from the same phylum. Carbon Fixation Pathways, Dicarboxylate-hydroxybutyrate cycle, 3-Hydroxypropionate bi-cycle, Hydroxypropionate-hydroxybutylate cycle, Calvin-Benson-Bassham (CBB) cycle, Reductive Tricarboxylic Acid (rTCA) cycle, and Reductive Glycine Pathway (RGP) composed by glycine cleavage system (GCS) and tetrahydrofolate (THF) methyl branch, and the Bacterial-type and Archaeal-type Wood-Ljungdahl Pathways (WLPs), which involve the carbon monoxide dehydrogenase/acetyl-CoA synthase (*CODH/ACS*) complex and the THF methyl branch, as well as the *CODH/ACS* and Tetrahydromethanopterin (H_4_MPT) methyl branch, respectively. Nitrogen Metabolism, Denitrification, Dissimilatory nitrate reduction, Nitrification, Assimilatory nitrate reduction, and Nitrogen fixation. Sulfur Metabolism, Dissimilatory sulfate reduction and oxidation, Assimilatory sulfate reduction, and Sulfur reductase activity. Indole Metabolism, Indole-3-acetic acid (IAA) biosynthesis pathway. The bar represents the key gene prevalence in metagenomic and metatranscriptomic data, determined by the proportion of samples in which the gene is present across the total samples.

Our analyses identified previously undescribed metabolic potential led by novel archaea. We profiled 3,437 distinct KEGG Orthologies (KOs) across 1,645 archaeal MAGs, focusing on those involved in key biogeochemical transformations such as carbon and nitrogen (data S4, data S5). We reveal that these newly identified archaeal lineages broaden the functional potential of their respective clades. Specifically, key metabolic genes underlying core ecological processes are highly enriched in the newly recovered MAGs but systematically absent in previously characterized lineages of the same taxonomic class (marked with grey * in Fig. 1C). Crucially, a complete archaeal-type WLP was widely detected across Halobacteriota, suggesting that this lineage may harbor substantial potential for autotrophic carbon fixation. Additionally, these newly identified lineages expand the phylogenetic distribution of the bacterial-type Wood-Ljungdahl Pathway (WLP) into multiple archaeal clades(*27*), particularly within Bathyarchaeia and Nitrososphaeria (Fig. 1C). Numerous novel lineages possessed an intact glycine cleavage system (GCS). This distinct genomic architecture indicates a widespread potential for carbon assimilation via the reductive glycine pathway (RGP) using the tetrahydrofolate (THF) methyl branch(*28*). Collectively, these findings reveal a highly modular and mixotrophic carbon-fixation strategy in soil archaea, indicating that many lineages possess greater metabolic flexibility than previously recognized, potentially contributing to the global soil carbon sink. Furthermore, we identified a widespread distribution of indole-3-acetic acid (IAA) biosynthetic genes (*ALDH*, *iaaH*), particularly in Thermoplasmata and Halobacteriota, challenging the prevailing view that archaeal auxin production is rare (*29*), and suggesting a previously underappreciated role of soil archaea in plant–microbe interactions(*30*).

Importantly, these newly identified archaeal lineages not only possess the extensive genetic potential for key biogeochemical cycling, but also exhibit substantial activities. Relevant functional genes were detected in 87.3% of soil metagenomes (*metaG*) and actively detected (*metaT*) in 58.5% of meta-transcriptomes (Fig. 1C, fig. S1C, data S5). This compelling cross-omic evidence establishes that soil archaea are not marginal constituents of the soil microbiome, but metabolically populations driving core global biogeochemical cycles.

### Soil archaeal genomes self-assemble into distinct guilds

To investigate the metabolic organization of soil archaeal genomes, we clustered them based on their encoding KO profiles into five distinct functional guilds (autotrophic nitrifier Guild #1, mixotrophic nitrifier Guild #2, minimalistic metabolizer Guild #3, methane metabolizer Guild #4 and versatile metabolizer Guild #5) (Fig. 2A, fig. S2A, fig. S3A, data S4 and data S6), a pattern independently recovered by k-nearest (Fig. 2B) and t-SNE clustering (fig. S2A), reflecting distinct genomic trait combinations across the atlas.

**Fig. 2.**
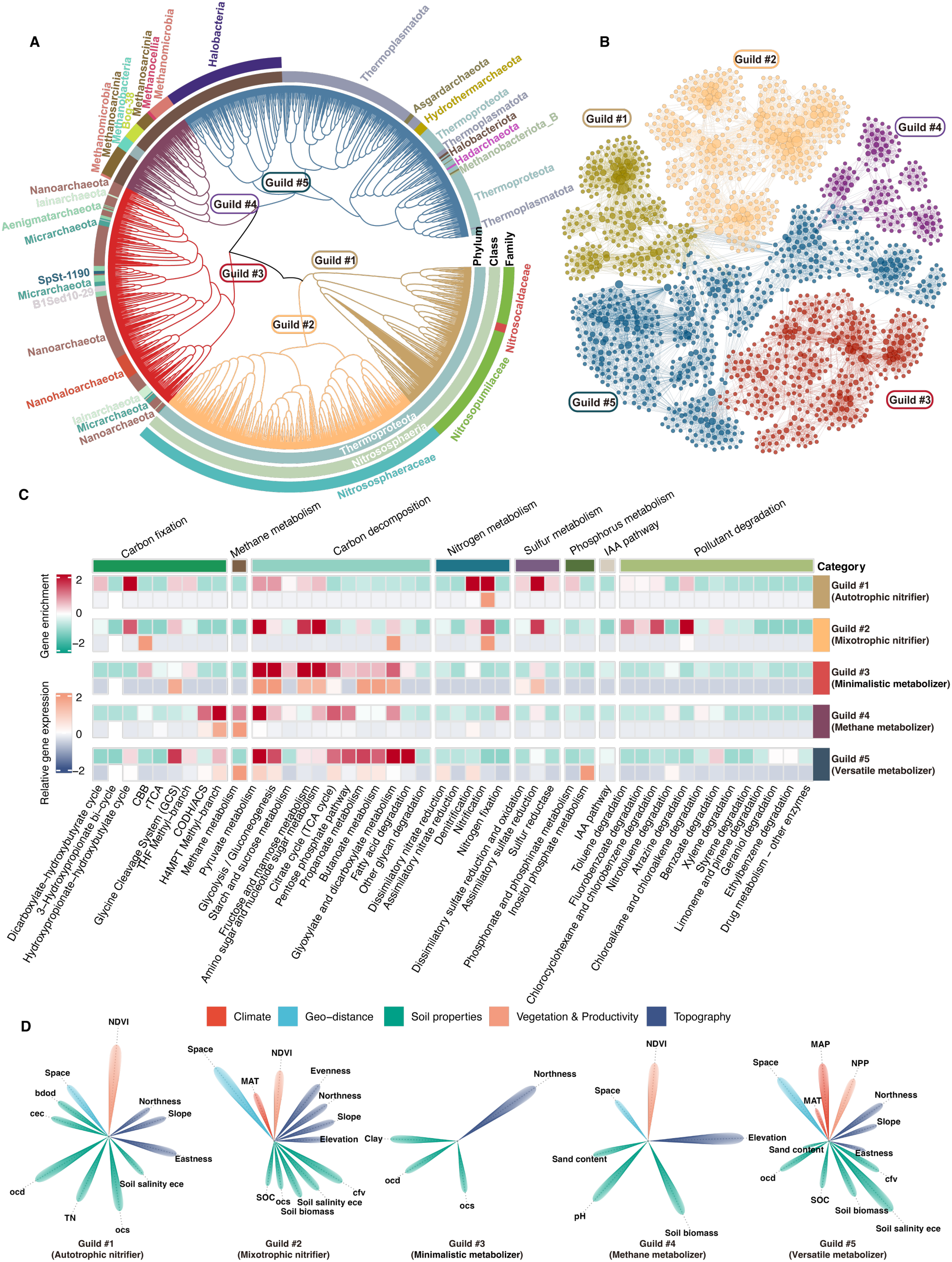
Composition and function landscape of global soil archaea. (**A**) Hierarchical clustering (Euclidean distance with Ward’s linkage) of the functional representative soil archaeal MAGs based on the matrix of Kos numbers. The colors of the branches correspond to the functional guilds, and the bars on the outside are indicative of the taxonomic affiliation of the MAGs at the phylum level. The counts of genomes and taxonomy of the five functional guilds are presented in fig. S2B. (**B**) Functional landscape of soil archaeal MAGs visualized via a k-nearest neighbor (k-NN) network. The network was constructed using a pairwise Jaccard distance matrix (k = 15), which accounts for the presence or absence of KO profiles across 1,645 functional representative MAGs. Each node represents an individual MAG, colored according to its assigned functional guild. Edges connect each genome to its 15 most similar neighbors in terms of functional repertoire. (**C**) The metagenomic KEGG pathway enrichment of the five soil archaeal functional guilds (top); Metatranscriptomic Gene expression of the five soil archaeal functional guilds (bottom). (**D**) Deviance of environmental drivers explained by db-RDA models for the abundance of five functional guilds. *I.perc* represents the independent percentage contribution of each environmental variable to guild distribution as estimated by db-RDA. All the drivers displayed were significant threshold responses (FDR < 0.05, Benjamini–Hochberg).

Though both the autotrophic nitrifier guild and mixotrophic nitrifier guild are dominated by *Thermoproteota*, they exhibit divergent genomic repertoires. The autotrophic nitrifier guild, comprising 226 nitrifying genomes (*Nitrosocaldaceae*, n = 10; *Nitrosopumilaceae*, n = 216 genomes), acts as chemolithoautotrophic specialists, named autotrophic nitrifier (Fig. 2A, fig. S2BC, data S6). It couples strong transcription for nitrification (*amoABC*: *metaG* = 714, *metaT* = 21.59) with HP–HB–based carbon fixation and sulfur assimilation, while exhibiting comparatively weak expression of central carbon pathways (Fig. 2C, fig. S2C). This oligotrophic-adapted lifestyle is primarily driven by surface productivity (Mean NDVI) (Independent percentage contribution, *I.perc* = 18.97%*, r^2^* = 0.20), soil organic carbon density (ocd) (*I.perc* = 15.10%*, r^2^* = 0.22), and total nitrogen (*I.perc* = 10.08%*, r^2^*= 0.12) (Fig. 2D). In contrast, Guild #2 (*Nitrososphaeraceae*, n = 394 genomes) functions as opportunistic mixotrophs. It integrates nitrification with active carbohydrate and xenobiotic degradation (atrazine: *metaT* = 2.08; toluene: *metaT* = 0.102) (Fig. 2C, fig. S2C, data S4 and S5), reflecting metabolic plasticity to scavenge pollutants in anthropogenically stressed environments and we thus call this function guild mixotrophic nitrifier guild (Fig. 2A, data S6). Its enrichment is decisively filtered by soil electrical conductivity of saturated soil extract (soil ECe: *I.perc* = 21.47%, *r²* = 0.17) and annual precipitation (MAP; *I.perc* = 13.52%, *r^2^* = 0.28) (Fig. 2D, data S8 and S9).

The minimalistic metabolizer guild comprises 348 genomes, predominantly affiliated with the DPANN superphylum (Fig. 2A, fig. S2bc, data S6) and is characterized by genome reduction and limited metabolic capacity, calling it minimalistic metabolizer. These organisms rely on basal glycolysis and amino-sugar turnover (Fig. 2C, fig. S2C), consistent with auxotrophic or symbiotic lifestyles(*31*, *32*). Their distribution is best explained by topographic northness (*I.perc* = 50.72%, *r²* = 0.56) and clay content (*I.perc* = 21.05%, *r²* = 0.64) (Fig. 2D, data S8 and S9), suggesting that minimalistic metabolizer are spatially structured by local topographic exposure and soil texture. The methane metabolizer guild (n = 134 genomes) encompasses both methanogenic (e.g., Methanosarcina) and methanotrophic (ANME) lineages (Fig. 2A, fig. S2B). These genomes encode and transcribe methyl-coenzyme M reductase (*mcrABCDG*: *metaG* = 586, *metaT* = 3.01), with diazotrophic potential additionally detected in methanogenic members, underscoring their genetic capacity to mediate methane and nitrogen transformations. This metabolism is regulated by soil properties including microbial biomass (*I.perc* = 19.77%, *r²* = 0.31), and pH (*I.perc* = 19.39%, *r²* = 0.34) (Fig. 2D, data S8 and S9).

The versatile metabolizer guild is the most taxonomically heterogeneous group, spanning seven phyla (Fig. 2A, fig. S2BC, data S6) and illustrating functional convergence toward a versatile, mixotrophic repertoire. This guild exhibits versatile metabolic activity across fatty-acid β-oxidation, C₁ processing, and N, P, S-cycling modules, which we term the versatile metabolizer guild (Fig. 2C, fig. S2BC, data S4 and S5). Its ubiquitous distribution aligns with complex environmental matrices, particularly soil coarse fragments (*I.perc* = 12.92%, *r²* = 0.29) and landscape evenness (*I.perc* = 10.32%, *r²* = 0.15) (Fig. 2D, data S8 and S9). Collectively, these results demonstrate that soil archaea occupy a highly structured functional landscape defined by metabolic trade-offs and environmental filtering.

### Biogeographic atlas of soil archaea worldwide

To delineate the global spatial partitioning of soil archaea, we mapped the distributions of the five metabolic guilds across terrestrial ecosystems using random forest models parameterized with global environmental variables (Fig. 3). Rarefaction and coverage-based analyses indicated that our dataset captured 96 to 99% of the estimated archaeal genome diversity overall, although completeness varied across guilds (fig. S4), whereas spatial representativeness was evaluated independently via model validation and extrapolation analyses. Across all five guilds, vegetation productivity—indexed by the normalized difference vegetation index (NDVI)—consistently ranked among the strongest predictors alongside edaphic and climatic variables(*33*).

**Fig. 3.**
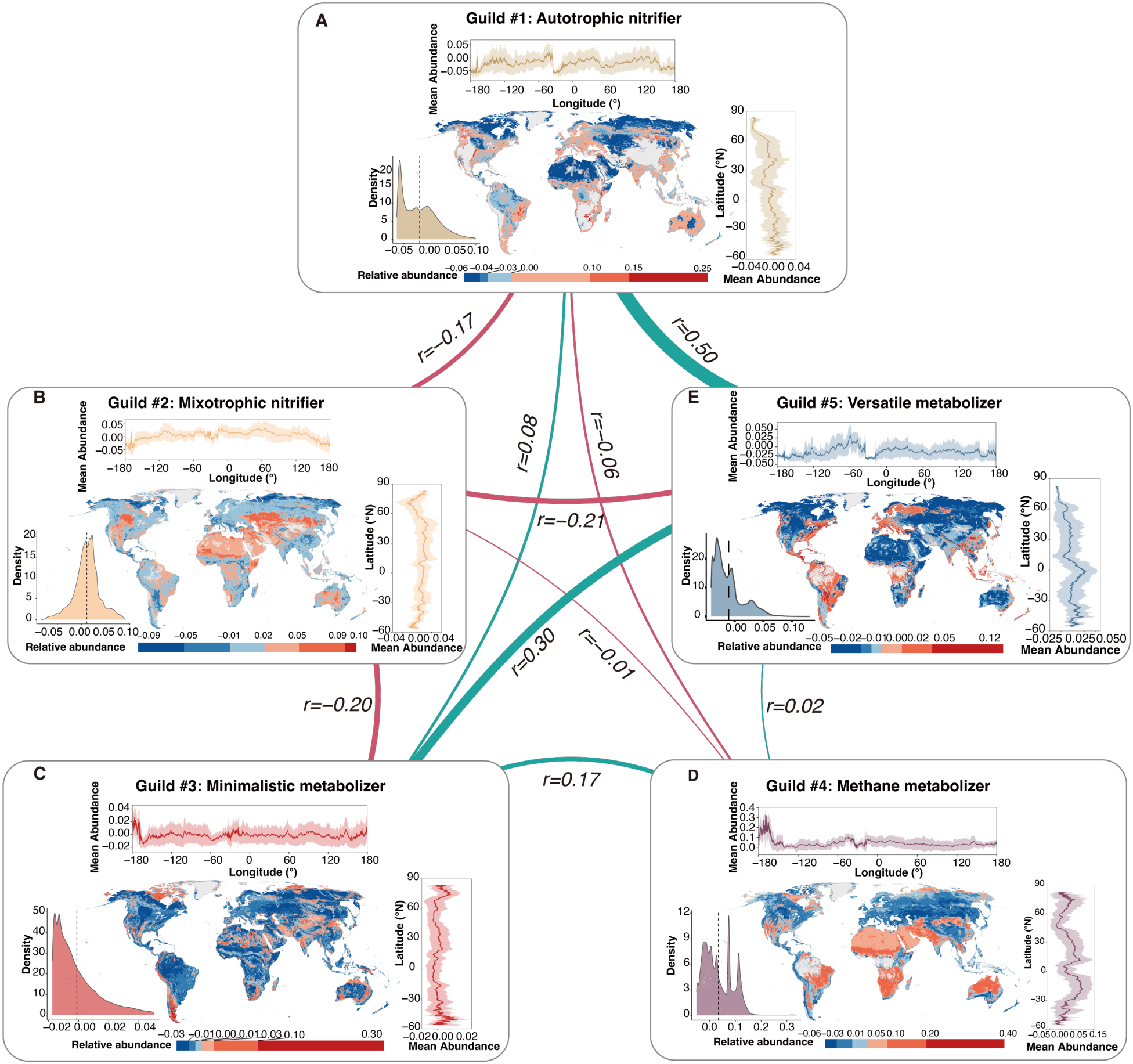
A global biogeography atlas of soil archaea. (**A-E**) Predicted relative abundance of autotrophic nitrifier (Guild #1), mixotrophic nitrifier (Guild #2), minimalistic metabolizer (Guild #3), methane metabolizer (Guild #4), and versatile metabolizer (Guild #5) under contemporary environmental conditions. Guild-level abundance was standardized using z-score transformation within each functional guild. Marginal density and latitudinal-gradient plots show the frequency distributions and latitudinal shifts of predicted guild abundances. The correlation network and matrix summarize significant Spearman rank correlations among predicted guild abundances (*p* < 0.05). Grey areas indicate environmentally extrapolated grid cells where the ridge-regularized Mahalanobis distance exceeded the theoretical chi-square 0.90 threshold for the corresponding number of predictors (see Methods, fig. S5-7 and fig. S11). Full model configurations, including comprehensive cross-validated performance metrics (e.g., R^2^, RMSE, AUC, and TSS), spatially restricted validation results, and residual spatial-autocorrelation statistics, are provided in Supplementary Materials.

The five guilds exhibited distinct global distributions and pairwise spatial associations. The versatile metabolizer guild #5 showed a broad geographic distribution, with high predicted relative abundance across both tropical and temperate regions (Fig. 3E). Its predicted abundance correlated positively with that of the autotrophic nitrifier guild #1 (*r* = 0.50, *P* < 0.05) and the minimalistic metabolizer guild #3 (*r* = 0.30, *P* < 0.05) (Fig. 3A, C, and E), indicating spatial co-occurrence at the macroecological scale(*34*, *35*). By contrast, the mixotrophic nitrifier guild #2 correlated negatively with the versatile metabolizer guild #5 (*r* = -0.21, *p* < 0.05) and the metabolic minimalist guild #3 (*r* = -0.20, *p* < 0.05), indicating pronounced spatial segregation (Fig. 3B, C, E).

The autotrophic nitrifier guild #1 and mixotrophic nitrifier guild (*r* = -0.17, *p* < 0.05) display a significant negative spatial association and contrasting latitudinal patterns (Fig. 3A, B). The mixotrophic nitrifier guild #2 exhibited elevated predicted abundance across major mid-latitude agricultural regions—including eastern China, Europe, and the US Midwest—where the predicted abundance of the autotrophic nitrifier guild #1 was comparatively low(*36*). Meanwhile, the methane metabolizer guild #4 showed a geographically restricted, bimodal distribution, with higher predicted abundance concentrated in high-latitude boreal zones and tropical or subtropical flooded agricultural systems, notably paddy soils in Southeast Asia (Fig. 3D). Although the spatial correlation between the methane metabolizer guild #4 and the versatile metabolizer guild #5 was statistically significant, the correlation was extremely weak (*r* = 0.02, *p* < 0.05), indicating little correspondence between their predicted global distributions. Collectively, this global atlas resolves distinct spatial partitioning and pairwise co-distribution patterns among major archaeal metabolic strategies across terrestrial biomes.

### Anthropogenic land use alters the diversity and function of soil archaea

To evaluate how land use shapes the spatial organization of soil archaea, we compared the relative abundance and composition of the five metabolic guilds across ecosystems. We uncovered a shift in archaeal functional organization associated with human land-use change. Agricultural uplands exhibited strong environmental filtering, resulting in communities dominated by autotrophic and mixotrophic nitrifier guilds, whereas highly managed paddy soils showed simplified archaeal metabolic structures compared with natural wetlands (Fig. 4A). These patterns indicate differences in the functional organization of soil archaeal communities across land-use types.

**Fig. 4.**
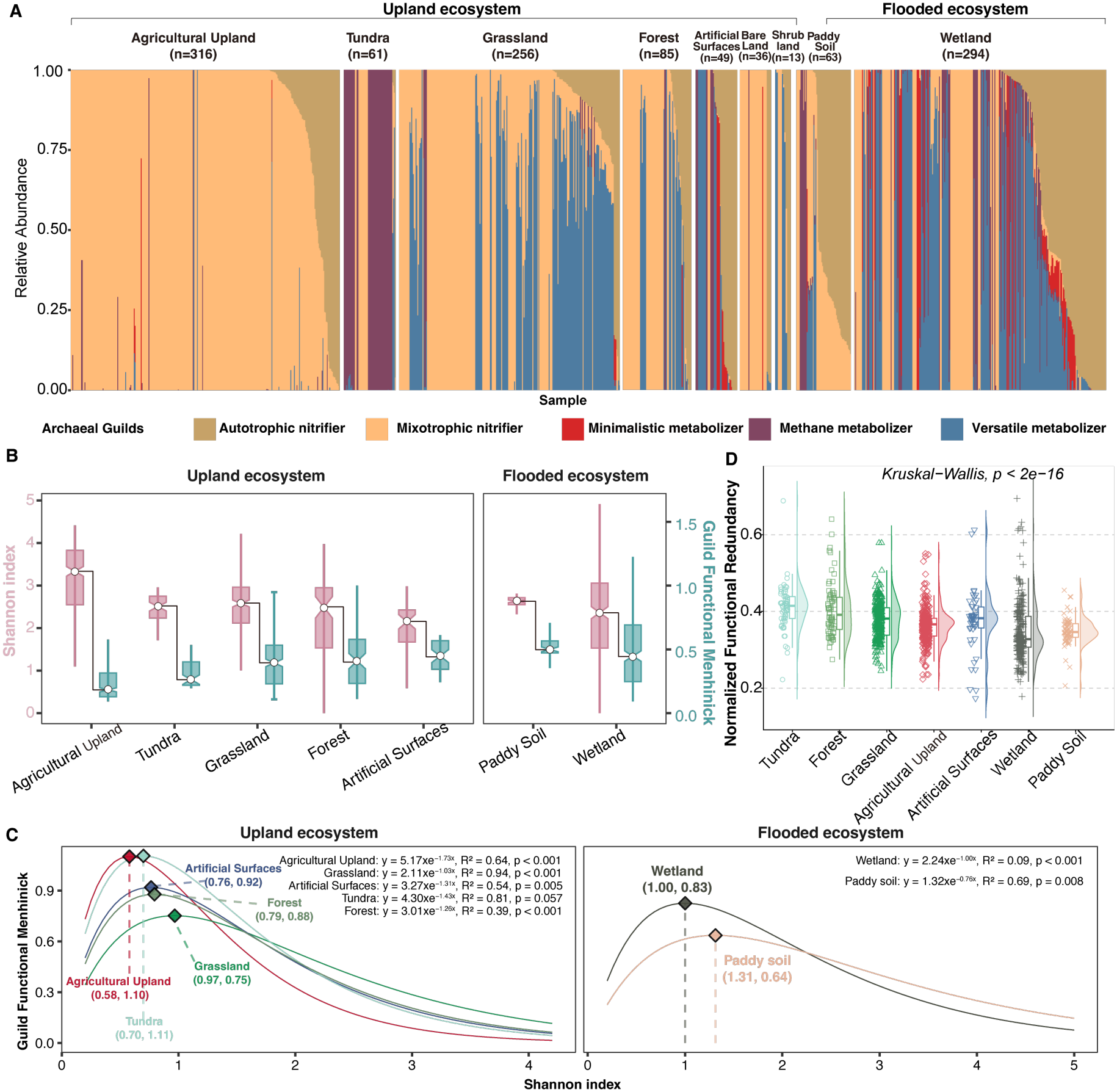
Anthropogenic land use restructures the taxonomic and metabolic strategy diversity of soil archaea. (**A**) Relative abundance of five archaeal guilds across different soil ecosystems. Note that agricultural upland excludes paddy soil. (**B**) Taxonomic diversity (Shannon index, pink; left y-axis) and functional guild diversity (Guild Functional Menhinick, GFM, teal; right y-axis) across different ecosystems. The central point represents the median, and error bars indicate the standard deviation. (**C**) Relationship between taxonomic and functional guild diversity across distinct soil ecosystems. Solid curves represent non-linear model fits based on the Ricker population kinetics framework (y =*a* · *x* · *e*^−*b*·*x*^ (*a* > 0, *b* > 0)) (see Methods). The mathematical peak of each curve denotes the ecosystem-specific ecological threshold (*TD_threshold_*), marking the critical threshold where taxonomic inflation transitions from expanding functional capacity to driving systemic functional collapse. (**D**) Normalized Functional Redundancy (nFR) (see Methods) of soil archaeal community across soil ecosystems (fig. S3) (Kruskal-Wallis test, *p <* 2.2e-16).

To further investigate whether this functional simplification was reflected in soil archaeal community assembly, we compared *β* diversity based on both taxonomic and functional compositions. Both taxonomic and functional compositions exhibited significant differentiation among different biomes (fig. S4A, B), indicating that ecosystem-specific environmental filtering may shape archaeal community structures. However, the magnitude of taxonomic and functional differentiation decoupled, particularly in agricultural ecosystem (fig. S8C).

To quantify this divergence, we applied the Guild Functional Menhinick index (GFM) as defined by Menhinick, al.(*37*). We found evidence that while agricultural uplands exhibit the highest taxonomic diversity (Shannon index, TD), they possess disproportionately low diversity of archaeal metabolic functional strategies (Fig. 4B, fig. S8D, E). This decoupling likely arises because agricultural uplands support a high number of related taxa within the nitrifier guilds, leading to increased taxonomic turnover alongside a homogenization of archaeal metabolic functional strategies.

Quantifying the relationship between taxonomic diversity (TD) and metabolic strategy diversity across ecosystems revealed a consistent nonlinear scaling pattern characterized by distinct statistical breakpoints (Fig. 4C, fig. S9), aligning with saturating diversity–function relationships documented across terrestrial bacteria and fungi(*38*). Notably, agricultural upland exhibited the lowest breakpoint along the taxonomic gradient (*TD_threshold_* = 0.58), and maintained the lowest overall archaeal metabolic strategy diversity at high taxonomic diversity (Fig. 4C), whereas higher breakpoints occurred in artificial surfaces (0.76), tundra (0.70), forests (0.79), grasslands (0.97), and flooded paddy soils (1.31) (Fig. 4B, C). However, because anthropogenic land uses are spatially confounded with underlying climatic gradients and edaphic conditions at the macroecological scale, these ecosystem-level divergences likely reflect the combined filtering of background climate and management intensity rather than land-use effects alone(*39*).

We further assessed whether the observed taxonomic–functional relationship was sensitive to taxonomic resolution. The shape and magnitude of the relationship varied across taxonomic ranks (fig. S10), indicating that estimates of taxonomic–functional decoupling depend on the resolution at which taxonomic diversity is quantified. Nevertheless, agricultural uplands consistently exhibited high taxonomic diversity paired with restricted archaeal metabolic strategy diversity (Fig. 4D). Collectively, these findings demonstrate that anthropogenic ecosystems can sustain high archaeal taxonomic diversity without a corresponding expansion in metabolic functional strategies, driving a decoupling between taxonomic and functional dimensions of soil archaeal biodiversity (*40*).

### Projected changes in soil archaeal diversity under alternative cropland scenarios

To evaluate how future agricultural land-use trajectories could reshape soil archaeal diversity, we projected spatial patterns of TD and the GFM to 2100 across alternative Shared Socioeconomic Pathways (SSPs) representing distinct cropland scenarios (Fig. 5). Contemporary bivariate mapping identified pronounced spatial hotspots of soil archaeal taxonomic and metabolic strategies diversity (Fig. 5A). Regions characterized by high TD paired with low GFM, indicated by red zone, which were concentrated across major intensive agricultural belts, including the North American Great Plains, Western and Central Europe, the Indo-Gangetic Plain, and northern China, illustrating where elevated taxonomic diversity coincides with a narrowed repertoire of metabolic strategies of soil archaea.

**Fig. 5.**
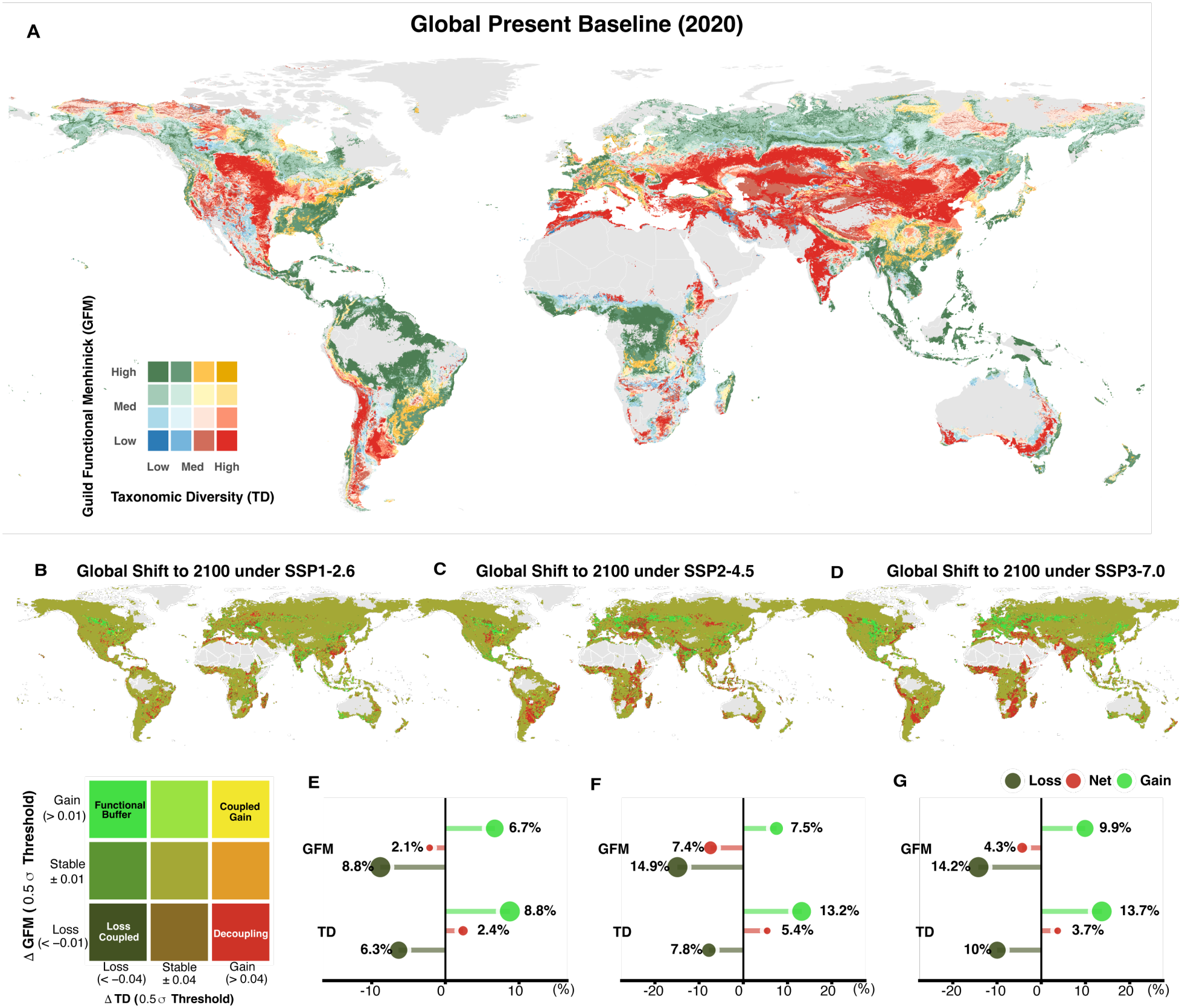
Changes of global soil archaeal taxonomic and functional guild diversity. (**A**) Global biogeography prediction of the current TD and GFM. Global hotspots were also calculated using a Getis-Ord Gi* spatial clustering method(*46*) (fig. S16). (**B to D**) Bivariate spatial projections detailing the predicted changes in TD and GFM by 2100 under three shared socioeconomic pathways: SSP1-2.6 (Limited agricultural expansion) (**B**) SSP2-4.5(Baseline agricultural sprawl) (**C**) SSP3-7.0 (Severe agricultural sprawl) (**D**). The 3 × 3 bivariate color scale illustrates the spatial coupling and decoupling between the two diversity dimensions relative to the baseline. Changes in Guild Functional Menhinick (ΔGFM) and Taxonomic Diversity (ΔTD) are categorized using a 0.5*σ* threshold. Variations within ±0.5 standard deviations (*σ*) of the baseline are defined as Stable, whereas changes exceeding this range are classified as Gain or Loss. (**E to G**) Corresponding quantitative assessments of global area changes under SSP1-2.6 (**E**), SSP2-4.5 (**F**), and SSP3-7.0 (**G**). Diverging lollipops quantify the proportion of global land area experiencing gross spatial expansion (Gain, green) and contraction (Loss, dark blue). Red lollipops denote the net percentage change. Grey areas indicate environmentally extrapolated grid cells where the ridge-regularized Mahalanobis distance, calculated in the standardized space of the final model predictors, exceeded the theoretical chi-square 0.90 threshold for the corresponding number of predictors.

Scenario projections revealed divergent spatial responses across all cropland scenarios (Fig. 5B-D). Across mid- and low-latitude agricultural regions, projections indicated continued taxonomic–metabolic decoupling, characterized by decreases in GFM despite stable or increasing TD (*41*, *42*). Notably, this divergence was most pronounced under the intermediate SSP2-4.5 scenario—which entails substantial cropland expansion and management intensification, resulting in a global net reduction of 7.4% in GFM alongside a 5.4% net increase in TD (Fig. 5, C and F). By contrast, SSP3-7.0 yielded a smaller net contraction in global GFM, reflecting differences in the spatial extent and distribution of projected cropland changes across latitudes (fig. S12).

Conversely, high-latitude regions dominated by natural biomes, including boreal forests and tundra, exhibited opposing trajectories across scenarios, showing projected increases in GFM even where TD remained stable or declined (Fig. 5B-D). By resolving the thresholds of archaeal functional dynamics, we project severe functional degradation in future agricultural uplands, exposing a profound vulnerability within agroecosystems (fig. S13). Together, these scenario analyses highlight a persistent spatial divergence in how soil archaeal taxonomic and metabolic diversity respond to projected cropland changes, underscoring the necessity of tracking both dimensions when evaluating terrestrial archaeal communities (*43–45*).

## Discussion

Our global atlas of soil archaea reveals a previously underexplored reservoir of archaeal genetic and metabolic diversity and ecosystem-relevant functional potentials, providing a foundational resource for future studies of archaeal evolution and soil ecosystem functioning(*47*, *48*). Despite their ecological importance, the cultivability of soil archaea remains exceptionally low, primarily constrained by their naturally low abundance, slow growth rates, and stringent environmental dependencies(*49*, *50*). Concurrently, as recent studies utilizing metagenomic data mining and experimental validation begin to unlock the biotechnological potential of archaea, including applications related to antimicrobial resistance mitigation(*51*) and the discovery of novel defense systems(*52*, *53*), our genome repository therefore offers a basis for prioritizing archaeal lineages and functions for future cultivation and biotechnological exploration. However, several methodological limitations inherent to genome-resolved metagenomics must be explicitly acknowledged. First, standard short-read sequencing and binning algorithms inherently favor abundant populations, meaning that the true genomic and metabolic breadth of rare, low-abundance soil archaea remains systematically underrepresented(*54*). Second, functional inference relies heavily on existing reference databases such as KEGG, leaving a substantial fraction of uncharacterized archaeal genes outside our current metabolic classifications, while metagenomic and metatranscriptomic abundances reflect genetic potential rather than direct *in situ* enzymatic rates. Future integration with long-read sequencing, single-cell genomics, and metaproteomic or stable-isotope validations will be essential to overcome these technical constraints (*55*). Bridging this methodological gap is critical for moving beyond fundamental discovery, supporting future ecological and biotechnological exploration of soil archaea.

By linking high-resolution genomes with spatial modeling, our framework shifts the ecological perspective from taxonomy-centric inventories to metabolic functional strategies, revealing macroecological patterns that diverge from classical biodiversity metrics(*56–58*). Nevertheless, interpreting these global spatial patterns and scenario projections requires recognizing key analytical limitations. By integrating genome-based metabolic potential analysis with spatial modeling, our map goes beyond taxonomic diversity and provides a more comprehensive depiction of the global characteristics of soil archaea. This approach is consistent with recent global assessments of soil biodiversity and mycorrhizal fungi(*46*, *59*), although these studies have issues with uneven sampling. However, this predictive method offers a practical means to integrate geographically dispersed observational data with environmental information to identify broad biogeographic patterns. Nevertheless, incomplete genomes and reference annotations limit functional inference, and the inferred metabolic potential cannot determine the actual activity. Uneven sampling limits spatial extrapolation, and the co-variations between land use, climate, and soil properties also make it impossible to simply attribute the observed patterns to agricultural management. Scenario predictions also assume that current spatial relationships will remain applicable in future conditions. Therefore, these analyses describe the distribution of archaea functional potential and its potential redistribution, but do not directly quantify changes in biogeochemical processes (*60*, *61*). Ultimately, determining whether these spatial patterns and cryptic functional responses are mirrored in bacterial, fungal, and faunal assemblages remains a critical frontier for future cross-kingdom syntheses.

The global spatial distributions revealed by our atlas reflect fundamental trade-offs in archaeal metabolic strategies across terrestrial ecosystems. Specialized lineages—such as autotrophic nitrifiers and methane-cycling archaea—exhibit restricted niches constrained by specific physicochemical gradients and substrate availabilities, whereas versatile metabolic clusters display broad environmental tolerances that support ubiquitous distributions. Consequently, this spatial complementarity underpins the baseline efficiency of global soil biogeochemical networks, yet it simultaneously highlights the vulnerability of these systems to anthropogenic perturbation(*62*). At the same time, our study is limited by a single-domain focus; because soil archaea operate within complex multi-kingdom interaction networks, inferring ecosystem-level biogeochemical stability without concurrent bacterial, fungal, and viral dynamics captures only part of the soil food web. Extending this atlas-based framework to cross-kingdom syntheses will provide a more complete mechanistic basis for evaluating global microbiome responses to environmental filtering.

Translating these genomic insights into actionable biodiversity conservation strategies requires reconciling microbial biogeography with existing policy frameworks. A critical limitation for immediate conservation application is the disconnect between genomic discovery and legal protection frameworks: although our projections identify pronounced metabolic strategy compression in managed ecosystems, it remains unknown whether current global protected area networks adequately capture and sustain these vulnerable archaeal assemblages within natural refugia. Intersecting our global archaeal atlas with conservation databases (such as the World Database on Protected Areas) represents a vital next step to evaluate the efficacy of existing reserves in preserving archaeal functional diversity(*63*). Ultimately, anchoring planetary-scale genomic cartography in transparent methodological boundaries is imperative for aligning microbial ecology with international biodiversity targets and safeguarding the functional integrity of global soils.

## Author contributions

Conceptualization: B.M., J.X., C.L., M.D.-B.; Methodology: C.L., J.J., T.S.-S., Z.K., L.C.; Investigation: C.L., J.J., T.S.-S.; Visualization: C.L.; Funding acquisition: B.M., J.X., C.L., J.J.; Project administration: B.M., J.X., L.C., M.D.-B.; Supervision: B.M., J.X., L.C., M.D.-B.; Writing – original draft: C.L.; Writing – review & editing: C.L., J.J., Y.W., R.X., L.Z., X.L., L.L., Z.K., L.X., L.C., M.D.-B., T.S.-S., W.L., X.L., J.Z., Y.Z. and B.M., J.X.

## Data, code, and materials availability

All of the data and protocols used in this article are publicly available on Dryad (https://doi.org/10.5061/dryad.cjsxksnq9) and Figshare (https://doi.org/10.6084/m9.figshare.32012226). The soil archaeal catalogue reported in this paper have been deposited to NCBI GenBank under the Bioproject accession number: PRJNA983538. All the code for visualization used in this article is publicly available on GitHub [https://github.com/Caiyulu-818/Global-altas-of-soil-archaea]. The 10 m Global Land Cover Map (LCM) for 2020 (https://land.copernicus.eu/en/products/global-dynamic-land-cover), the Global cropland layer under different scenarios (https://zenodo.org/records/5759237)(64) were used for global soil archaeal scenario analysis. All statistical analyses for generating figures were performed using the R environment v4.1.2.

