## Supplementary materials for "A global atlas of soil archaea"

Caiyu Lu *et al.*

Corresponding author: Jianming Xu, [jmxu@zju.edu.cn](mailto:jmxu@zju.edu.cn)

**The PDF file includes:**

Materials and Methods

Supplementary Text

Figs. S1 to S19

References

**Other Supplementary Materials for this manuscript include the following:**

Data S1 to S20

Materials and Methods

### Collection and reconstruction of soil archaeal genomes

We retrieved 4,128 soil archaeal MAGs from 3,621 soil metagenomic samples (data S1) previously described in Ma et al.(*63*). We selected 2,666 archaeal MAGs from the published SMAG catalog representing 6.67% of its 40,039 MAGs. We compiled an additional 1,300 soil metagenomes and reconstructed 1,462 archaeal MAGs from them using the same metagenomic processing and genome reconstruction workflow described by Ma et al.(*63*). In addition, we included 82 soil-derived archaeal genomes from the Genome Taxonomy Database (GTDB, Release v214)(*64*) based on entries annotated with soil as the isolation source. Genome quality was assessed using CheckM2 (v.1.0.1)(*26*), which estimates completeness and contamination using machine-learning models and is suitable for evaluating reduced genomes, including *Nanoarchaeota*. After quality filtering, this procedure yielded 3,800 soil archaeal genomes for downstream analyses (data S2).

### Taxonomic assignment and phylogenetic analysis of soil archaeal MAGs

The 3,800 soil archaeal genomes were taxonomically classified using GTDB-Tk (v.2.4.0)(*65*) with the classify_wf workflow and default parameters against GTDB (release 214). To evaluate the expansion of archaeal diversity represented by the soil archaeal genome dataset, we downloaded 4,444 representative archaeal genomes from the GTDB v214 database and clustered them with the orginal 3,800 soil archaeal MAGs using dRep (v2.2.4)(*66*)with parameter “-pa 0.9 -sa 0.95 -nc 0.10 -cm larger”, retaining genomes with CheckM2 completeness >50% and contamination <10%. This analysis resulted in 5,350 archaeal genome clusters for diversity expansion analysis (data S3). Phylogenetic analysis of the clustered archaeal genomes was performed using the alignment of 53 universal archaeal marker proteins generated by GTDB-Tk. The phylogenetic trees shown in Fig. 1B and Fig. 1C were inferred using IQ-TREE (v2)(*67*) with the best-fit model LG + F + R10, selected according to Akaike Information Criterion (AIC) and Bayesian Information Criterion (BIC).

### Function annotation of soil archaeal MAGs

To ensure data reliability and representativeness, we retained 1,645 soil-derived archaeal MAGs with CheckM2 completeness $\geq$80% and contamination $<$ 5%, spanning 16 archaeal phyla for subsequent analyses. Putative protein-coding sequences (CDSs) of these MAGs were predicted using Prodigal (v2.6.3)(*68*) with the ‘-p single’ parameter. The predicted CDSs were clustered using MMseqs2(*69*) with the parameters “--min-seq-id 0.95 -c 0.9 --cluster-mode 2 --cov-mode 1”, and representative CDSs were annotated with eggNOGmapper (v2.1.6)(*70*) against the eggNOG database v5.0(*71*). KEGG Orthology (KO)(*72*) annotations were extracted from the eggNOG-mapper outputs for subsequent functional profiling (data S4, data S5).

### Delineation of archaeal functional guilds by hierarchical clustering

To delineate soil archaeal functional guilds, we constructed a binary matrix comprising 1,645 archaeal MAGs by 3,920 distinct KO functions as previously done(*73*) (data S4, data S6). Pairwise Euclidean distances were computed and hierarchical clustering was performed using Ward’s linkage (ward.D2). The resulting dendrogram was partitioned into discrete clusters using the cutree function. To determine the optimal number of functional guilds, we evaluated k values from 2 to 10 using average silhouette width, Gap statistic, dendrogram structure, and biological interpretability. Although higher k values, particularly k = 9 or 10, yielded statistically plausible partitions they produced several small clusters containing fewer than 100 genomes and over-partitioned the functional continuum, which was considered biologically and functionally insufficient for robust ecological inference(*74*). We therefore further assessed genome-level functional structure using t-distributed stochastic neighbor embedding (t-SNE) based on normalized KO profiles. The k = 5 solution yielded biologically coherent and statistically distinguishable guilds while avoiding excessive fragmentation of functionally related genomes (fig. S2A). This multi-evidence approach—spanning statistical, topological, and evolutionary perspectives—confirmed the optimal partition that captured macroecological patterns without overfitting, enabling robust downstream analyses of guild-environment relationships.

### Genome and guild-level relative abundance estimation

Metagenomic reads from soil samples were mapped to the 1,645 archaeal MAGs using CoverM (v0.6.1, <https://github.com/wwood/CoverM>) with the BWA-MEM aligner. Genome-level relative abundance was calculated using the CoverM genome command with the -m relative_abundance option. To ensure high-confidence read mapping, we required a minimum read identity of 95% (--min-read-percent-identity 95), a minimum aligned fraction of each read of 75% (--min-read-aligned-percent 75), and applied read-end trimming (--trim-min 10 --trim-max 90). Relative abundance was calculated as the percentage of total metagenomic reads in each sample that mapped to each MAG (data S7). For guild-level abundance estimation, genome relative abundances were first standardized using z-score transformation within each functional guild, and the standardized values of genomes assigned to the same guild were then averaged for each sample. This approach ensured that each genome contributed equally to the final abundance profile of its functional guild as described by Delgado-Baquerizo et al.(*9*).

### Functional enrichment analysis of soil archaea

To identify characteristic metabolic capabilities of the five archaeal functional guilds, we performed guild-associated KO representation analysis followed by KEGG pathway enrichment analysis. A KO-by-genome count matrix was constructed from the 1,645 archaeal MAGs, in which each entry represented the number of genes assigned to a given KO in each genome. KOs with zero counts across all genomes were removed prior to analysis. Differential KO representation among guilds was tested using DESeq2 (v1.40.2)(*75*) with the model design ~ Guild. Size factors were estimated using the poscounts method to account for sparse count data and differences in total KO counts among genomes. Pairwise comparisons were performed among all guilds, and significantly differentiated KOs were defined as those with Benjamini–Hochberg-adjusted p-values < 0.05 and absolute log₂ fold change > 1. For each guild, KOs consistently enriched relative to the other guilds were retained as guild-characteristic KOs. These KO sets were then subjected to KEGG pathway enrichment analysis using clusterProfiler (v4.6.2)(*76*) with all retained KOs as the background set and KEGG pathway annotations as the reference. Significantly enriched pathways were identified at FDR < 0.05 (fig. S2C, data S8).

### Metatranscriptomic analysis

To profile transcriptional activity of metabolic functions of the soil archaeal functional guilds, we analyzed 1,275 publicly available metatranscriptomic samples from the European Nucleotide Archive (ENA), as described in Zhao et al.(*77*). Open reading frames (ORFs) predicted from the 1,645 MAGs using Prodigal (v2.6.3) described above were used as the reference gene catalogue. To reduce redundancy, predicted protein sequences were clustered at 95% identity and 90% coverage using MMseqs2 (easy-linclust, --cluster-mode 2, --cov-mode 1), and representative sequences were annotated against KEGG to establish ORF–KO–pathway associations. For expression quantification, high-quality non-rRNA reads from each metatranscriptomic sample were mapped to the corresponding nucleotide ORF sequences using Salmon (v1.10.0)(*78*) in alignment-based mode to obtain transcript-per-million (TPM). ORFs were assigned to their source MAGs and then aggregated into the five functional guilds. To enable cross-guild comparison, Gene TPM in each sample was normalized by the median TPM of expressed genes within the same guild(*79*). ORFs with no detectable expression across the entire dataset were excluded from downstream analysis. The relative expression values were summarized at the guild–pathway level for functional interpretation and visualization.

### Functional redundancy calculation

Functional redundancy was used to quantify the extent to which functional potential was decoupled from taxonomic diversity in global soil archaeal assemblages and within each archaeal functional guild(*80*). Following previous frameworks (*81*), the taxonomic component used for functional redundancy estimation was quantified using the *Gini–Simpson* index, whereas functional diversity (*FD*) was estimated using abundance-weighted pairwise functional dissimilarities among genomes based on weighted Jaccard distances of KO profiles. Functional redundancy was calculated as$FR=Gini-Simpson- FD$, and normalized functional redundancy (*nFR*) as $nFR = FR/Gini-Simpson$ (Fig. 4D, data S10).

### Quantification of taxonomic and functional guild diversity relationship

To quantify taxonomic diversity, we calculated the Shannon index from genome-level relative abundances for each sample, as$H^{'}=-\sum p_{i}\ln p_{i}$, where $p_{i}$ represents the relative abundance of each detected genome. To precisely quantify the degree of relationship between taxonomic and functional diversity within the soil archaeal functional guild, we adapted Menhinick’s diversity index(*37*) while reducing the influence of variation in the number of detected archaeal genomes among samples, thereby allowing more comparable estimates across communities with different numbers of detected archaeal genomes (data S11). For each sample, we determined the total number of detected genomes (*N_genome_*) and the number of unique functional guilds they encompassed (*S_guild_*). To eliminate this sample-size dependency and statistical artifact caused by taxonomic accumulation, we calculated the taxonomic-functional Menhinick Coefficient ($\frac{S_{guild}}{\sqrt{N_{genome}}}$) to account for diversity-dependent accumulation effects. We further assessed whether the relationship between the Shannon index and GFM was sensitive to variation in genome number using partial correlation and multiple regression analyses including $N_{genome}$ as a covariate. The negative association remained significant after accounting for variation in $N_{genome}$ (data S12). Beta diversity was calculated using Bray–Curtis dissimilarities. Taxonomic composition was based on genome-level relative abundance profiles, whereas functional composition was based on sample-level KO profiles normalized to relative abundances. Non-metric multidimensional scaling (NMDS) was used to visualize differences among ecosystems, and statistical significance was evaluated using PERMANOVA with 999 permutations (fig. S8).

### Modeling and threshold detection of the taxonomic–functional decoupling

To model the relationship between binned soil archaeal taxonomic diversity (Shannon index, x) and functional guild diversity (GFM, y), we grouped into discrete 0.4-width bins, excluding bins with fewer than three replicates to eliminate stochastic noise. We fitted a parameterized Ricker population kinetics framework, y =$a\cdot x\cdot e^{-b\cdot x}$($a>0,b>0)$, which representing the mathematical optimum of global ecosystem performance. Specifically, the linear expansion coefficient (A) quantifies the initial functional gain driven by complementary niche filling, whereas the exponential attenuation constant (B) parameterizes the threshold of competitive exclusion induced by severe niche overlap. To identify the exact transition boundary into this stagnant plateau without qualitative bias, the deterministic ecological threshold was derived analytically from the first derivative ($\frac{d_{y}}{d_{x}}=0)$ as *x_threshold_* = $\frac{1}{b}$ and *y_threshold_* = $\left( \frac{a}{b} \right)\cdot e^{-1}$, representing the mathematical optimum of global ecosystem performance. Parametric estimation was executed via the Levenberg-Marquardt algorithm using the nlsLM function in R, with model robustness independently validated by calculating the pseudo-coefficient of determination (*Pseudo-R^2^*) (data S13).

### Environmental metadata processing

Environmental data were retrieved from 84 global layers and harmonized into a 0.01° resolution grid (EPSG:4326) using nearest-neighbor interpolation, as described in Ma et al.(*14*). To mitigate multicollinearity among predictors, we performed a stepwise variable selection procedure based on the Variance Inflation Factor (VIF). Beginning with the full set of 64 environmental variables, we iteratively computed VIF values and removed the variable with the highest VIF exceeding a threshold of 3. This process was repeated until all retained variables had VIF values below 3, indicating acceptable levels of multicollinearity. The procedure resulted in the selection of 22 non-collinear environmental predictors (fig. S6A, data S14), which were used in subsequent analyses to assess environmental drivers of archaeal community variation.

### Ecological analysis

To evaluate the relative influence of environmental and spatial variables on archaeal taxonomic and functional turnover, we performed distance-based redundancy analysis (db-RDA) described in ref.(*82*). Archaeal taxonomic and functional turnover was quantified using pairwise Bray–Curtis dissimilarities computed from abundance matrices and KO matrices with the vegdist function in the vegan (v2.6-4)(*83*). Principal coordinates analysis (PCoA) was then applied to the Bray–Curtis matrix, with correction for negative eigenvalues and all resulting axes were retained as response variables. To capture spatial structure, Moran’s eigenvector maps (MEMs) were generated using the principal coordinates of neighbor matrices (PCNM)(*84*, *85*), based on geodesic distances between sites. Spatial distances were computed via distGeo of geosphere (v1.5-20)(*86*), and PCNM vectors were produced with the pcnm function of vegan. These orthogonal eigenfunctions were used as spatial explanatory variables. The db-RDA models included both environmental and spatial predictors. To prevent overfitting, we applied forward selection using the forward.sel from adespatial (v0.3-21), with the adjusted R² of the global model as the selection threshold and 999 permutations for significance testing. The significance of the final models was evaluated using permutation tests using anova.cca and adjusted R² values were obtained via RsquareAdj. Significant environmental gradients were visualized using vector fitting (data S15). To further disentangle predictor contributions, we used hierarchical variation partitioning by rdacca.hp, which estimates the marginal explanatory power of each variable. The independent percentage contribution (*I.perc*) was calculated as the percentage of the total independent explained variation attributable to each predictor. Niche width was calculated for each taxon using Levins’ index(*73*), which was calculated with the package spaa (v.0.2.2) using a function obtained from the EcolUtils package (<https://github.com/GuillemSalazar/EcolUtils>). All statistical computations and visualizations were performed in R(*87*), tidyverse(*88*), dplyr(*89*), ggplot2(*90*).

### Geospatial modelling, validation and extrapolation analysis

Environmental variables were harmonized to a 0.01° grid in EPSG:4326 (WGS84) using nearest-neighbour resampling. Soil samples were assigned to grid pixels according to their geographic coordinates, and samples falling within the same pixel were averaged, resulting in 424 unique pixel-level observations for model training. For detection-based guild models, a guild was considered detected when it occurred in at least one constituent sample. The environmental predictors used for model fitting and global projection were drawn from the pre-defined set of 22 non-collinear variables described above. For each endpoint, candidate variables were first nominated from the corresponding db-RDA results and were then evaluated as alternative predictor subsets using out-of-fold validation. Final predictor sets were selected separately for each guild, TD and GFM according to predictive performance and spatial transferability (data S16).

We fitted endpoint-specific random-forest models using the ranger R package. Guilds 2, 4 and 5 were modelled as continuous abundance responses. Because preliminary continuous-abundance models for Guilds 1 and 3 showed limited spatial transferability, these guilds were modelled primarily as presence/absence responses. Continuous-abundance models for Guilds 1 and 3 were also retained as exploratory analyses and are reported. Raw-response, shifted log1p-transformed and hurdle random-forest formulations were compared for Guilds 2, 4 and 5. Candidate values of the number of variables considered at each split mtry were 1, √p, p⁄3 and p, where p is the number of predictors. Initial model screening used 150 trees, cross-validation models used 500 trees, and final global models used 2,000 trees. The minimum terminal node size was five for standard abundance forests and detection components, and three for positive-abundance components of hurdle models. For Guilds 1 and 3, unweighted and inverse-frequency-weighted probability forests were evaluated; final occurrence models used 1,000 trees, √p, a minimum terminal node size of three, and class weighting where it improved out-of-fold performance. TD and GFM were modelled independently using scenario-compatible random-forest models. TD was fitted on the original scale, whereas GFM was fitted using a shifted log1p transformation and back-transformed before mapping. TD/GFM forests used 2,000 trees, (mtry=√p), and a minimum terminal node size of five. Biome, coordinate-derived predictors and Moran eigenvector terms were evaluated during model development, but were retained in mapped models only when they could be represented consistently at sample locations and across the global prediction grid. The response formulation, predictor set and tuning configuration used for validation were identical to those used to generate each corresponding map.

To evaluate the model performance, we used multiple complementary validation strategies, including leave-one-out cross-validation, repeated random ten-fold cross-validation, biome-stratified ten-fold cross-validation and spatially restricted validation using k-fold nearest-neighbour distance matching, spatial k-means clustering or spatial grid blocking, as appropriate for each endpoint. Models were evaluated using the coefficient of determination (R²) and root-mean-square error (RMSE); normalized RMSE was additionally reported where response scales differed substantially. Guild #1 and Guild #3 models were evaluated using the area under the receiver operating characteristic curve (AUC) and the true skill statistic (TSS). TSS was calculated from out-of-fold predictions using the threshold that maximized sensitivity plus specificity minus one. The final models showed guild-specific predictive performance. Guild #1 performed best under biome-stratified cross-validation, with AUC = 0.739 and TSS = 0.379, whereas Guild #3 showed the highest AUC under repeated random ten-fold cross-validation (AUC = 0.787, TSS = 0.516) and the highest TSS under biome-stratified cross-validation (AUC = 0.774, TSS = 0.552). Guild #2 showed the best performance under leave-one-out cross-validation, with R² = 0.539 and RMSE = 0.061; Guild #4 also performed best under leave-one-out cross-validation, with R² = 0.446 and RMSE = 0.119; and Guild #5 showed the strongest abundance prediction, with leave-one-out R² = 0.627 and RMSE = 0.037. Spatially restricted kNNDM validation provided a more conservative estimate of spatial transferability, with R² = 0.312 for Guild #2, R² = 0.128 for Guild #4 and R² = 0.129 for Guild #5, and AUC/TSS = 0.659/0.291 and 0.643/0.370 for Guilds 1 and 3, respectively. For TD, the selected raw-response random-forest model performed best under leave-one-out cross-validation, with R² = 0.389 and RMSE = 0.704 (normalized RMSE relative to the observed range = 0.170). For GFM, the selected shifted log1p random-forest model performed best under biome-stratified ten-fold cross-validation, with R² = 0.312 and RMSE = 0.225 (normalized RMSE = 0.161). Spatially restricted validation using spatial k-means yielded R² = 0.193 and RMSE = 0.810 for TD (normalized RMSE = 0.196), and R² = 0.244 and RMSE = 0.235 for GFM (normalized RMSE = 0.169). Besides, no final model showed significant positive residual spatial autocorrelation. The observed and expected Moran’s I values were −0.016 and −0.002 for Guild #1 (*P = 0.736*), −0.039 and −0.002 for Guild #2 (*P = 0.953*), −0.058 and −0.002 for Guild #3 (*P = 0.995*), −0.0004 and −0.002 for Guild #4 (*P = 0.465*), and −0.078 and −0.002 for Guild #5 (*P = 1.000*), indicating that the selected models did not retain significant residual spatial dependency. For TD and GFM, observed Moran’s I values were −0.023 and −0.075, respectively, compared with an expected value of −0.004 for both endpoints (*P = 0.753* for TD and *P = 0.994* for GFM). These results indicate that the selected models did not retain significant positive residual spatial dependency.

Environmental extrapolation was evaluated in the standardized space of the final predictor set using ridge-regularized Mahalanobis distance. Predictor values were centred and scaled using the training data, and the covariance matrix was stabilized by adding a diagonal ridge term (λ = 0.001) before inversion. For each grid cell, environmental distance was calculated as

$$D_{ridge}=\sqrt{Z^{T}{(\epsilon+\lambda I)}^{-1}Z}$$

where *Z* is the standardized predictor vector relative to the training mean, $\epsilon$ is the training covariance matrix and *I* is the identity matrix. For TD and GFM, the predictor space included both static environmental predictors and the scenario-specific cropland covariate. This assessment therefore quantified environmental novelty separately for each cropland scenario; no nearest-sample geographic-distance criterion was applied to the TD/GFM ridge-Mahalanobis workflow. We evaluated empirical 90th, 97.5th, 99th and 99.5th percentile thresholds, together with the equivalent theoretical 90% chi-squared reference threshold for the number of predictors based on the previous study(*46*). These thresholds were treated as sensitivity levels, rather than formal tests of statistical significance. Maps were accompanied by continuous extrapolation-risk layers and threshold-specific masks, allowing predicted patterns to be interpreted alongside the environmental representativeness of the underlying model domain. Detailed model configurations, cross-validation performance and extrapolation-threshold sensitivity are provided in data S17.

For the land-cover type, we used the 10-m resolution Global Land Cover 2020 GeoTIFF(*91*), which provides worldwide information on physical surface classes for the 2020 reference year. Finally, we summarized the distribution of archaeal guilds in this study for the three land-cover types where they were most widespread—agricultural upland, grassland, and wetland—on a 0.1° grid. Paddy soil fields were taken from reported data sources (Harvested area, A_h_ (m^2^))(*92*). The map was visualized using sf and tidyterra(*93*).

### Scenario analysis

To evaluate the driving effects of future socio-economic development on the trends of GFM (Guild Functional Menhinick) and taxonomic diversity, we employed the integrated scenario framework of Shared Socioeconomic Pathways (SSPs) and Representative Concentration Pathways (RCPs). Specifically, we explored three distinct pathways: SSP1-2.6, SSP2-4.5, and SSP3-7.0. These scenarios represent a gradient of future human interference and climate policies, ranging from sustainable land management and low-emission development (SSP1-2.6) to moderate socio-economic middle-of-the-road trends (SSP2-4.5), and finally to high-intensity agricultural expansion combined with high radiative forcing (SSP3-7.0). This approach allowed us to assess how varying agricultural pressures drive the global trend of soil GFM. We selected the 2020 globalCropland and 2100 globalCropland datasets from Cao et al. (*94*) to represent current and future land-use intensities, respectively. To ensure data consistency, these datasets were resampled and standardized to align with the spatial resolution of other global environmental factors used in this study. By integrating a Random Forest model with future land-use change scenarios, we projected the global soil GFM and species diversity (Shannon index) for the year 2100 (fig. S12). To quantify the global and habitat-specific area shifts of TD and GFM, we calculated the area-weighted extent of diversity gains and losses across 0.1° × 0.1° grids. Grid-cell areas were corrected for latitudinal variation using cosine latitude adjustment (data S18).

### Global hotspots for soil archaeal diversity identification

We defined diversity hotspots as statistically significant spatial clusters of high values for both TD and GFM, as per previous macrosystem definitions(*13*, *46*). The Getis-Ord $G_{i}^{*}$statistic was calculated for each 0.1° grid cell using a k-nearest neighbor (k=8) spatial weights matrix, effectively comparing each cell's local neighborhood to the global mean. The resulting z-scores were used to determine the degree of spatial clustering: significantly positive z-scores indicate "hotspots", while significantly negative z-scores indicate "coldspots". To account for multiple testing and spatial dependency across millions of grid cells, p-values were adjusted using the Benjamini-Hochberg False Discovery Rate (FDR) correction. Final hotspot classifications were stratified into three confidence tiers (90%, 95%, and 99%) based on corrected significance levels, providing a uniform metric to evaluate diversity shifts across all 2100. All temporal changes (2100 minus 2020, using forecasting predictions) were calculated using 2020 as a baseline to which all future predictions were compared (fig. S16).

### Uncertainty estimations

For spatial predictions of soil microbial diversity and functional guilds to be robust and applicable for policy planning, it is imperative to quantify and communicate the uncertainty associated with geospatial projections(*46*, *95*, *96*). Following recent macroecological mapping frameworks, we calculated the standard deviation (SD) of predictions across the bootstrap ensemble for each pixel to quantify the absolute magnitude of prediction variability. In addition, to assess the internal stability and structural uncertainty of our machine-learning models (Random Forest), we defined statistical uncertainty as the coefficient of variation (CV; standard deviation divided by the prediction mean). This metric was derived from an ensemble of n = 100 bootstrap models. While CV provides a scale-independent measure of relative uncertainty, SD captures the raw dispersion of ensemble predictions and was used as a complementary indicator of spatial prediction uncertainty (data S19, 20, fig. S5-7, fig. S17-19).

Supplementary Text

### Soil disturbance alters the structure and function of archaea

Notably, the functional guild diversity in agroecosystems is even lower than that of highly specialized forest soil microbiomes(*97*) (Fig. 4B, fig. S8). Besides, flooded ecosystems, such as paddy soils and wetlands, display a significant and consistent linkage between functional guild and taxonomic diversity. This synchronous variation in paddy soils is likely buffered by the dynamic dry-wet alternating cycles, which enhance species turnover and biogeochemical cycling to adapt to shifting aerobic-anaerobic conditions, in contrast to the more persistently anoxic conditions of natural wetlands(*98*) (Fig. 4B, fig. S8).

### Projected trajectories of soil archaeal diversity

Agroecosystems and artificial surfaces exhibit a transient functional steady state under moderate scenarios but undergo systemic archaeal functional contraction under extreme land-use expansion by 2100. In agroecosystems, this contraction reaches 38.8% of the projected area under the moderate SSP2-4.5 scenario, despite a concurrent 30.3% area gain in taxonomic diversity (fig. S13). This profound divergence provides quantitative evidence that taxonomic expansion can actively mask substantial functional loss. Conversely, other natural ecosystems undergo a lagged structural simplification toward archaeal functional homogenization across all scenarios (fig. S14 and fig. S15). These results reveal ecosystem-specific successional responses of soil archaea, demonstrating that anthropogenic ecosystems experience the strongest mismatch between taxonomic and functional guild diversity, and further supporting that soil disturbance fundamentally alters both the structure and metabolic capacity of archaea.

Under future scenarios, this taxonomic-functional decoupling is projected to undergo a dramatic global exacerbation. Driven by severe agricultural expansion (SSP3-7.0), bivariate projections predict a massive geographic proliferation of these ecologically vulnerable zones (fig. S12). These regions are projected to aggressively encroach into previously stable ecosystems, notably across the Amazonian margins, Sub-Saharan Africa, and high-latitude Eurasian steppes. This trend underscores critical ecological trade-offs; the drive to meet global food demands may necessitate a structural simplification of Earth’s remaining critical biomes, potentially crossing environmental thresholds that sustain soil microbial stability.

This trajectory is quantitatively substantiated by the diverging net area changes: across all SSPs, TD consistently exhibits a net global expansion, whereas GFM suffers a disproportionate contraction (Fig. 5E to G). Under the severe SSP3-7.0 scenario, the disparity is acute: a 3.7% net global expansion in TD is mirrored by a 4.3% net reduction in GFM. Even under the stringent mitigation of the SSP1-2.6 scenario, a net gain in TD (+2.4%) fails to prevent global functional loss (-2.1%) (Fig. 5E). Biome-specific projections further elucidate this paradox: agricultural intensification recruits a functionally redundant cohort of stress-tolerant opportunists while systematically purging specialized metabolic lineages. Furthermore, under SSP3-7.0, forest soil microbiomes experience a net functional loss (-2.6%) despite a net increase in TD (+2.9%) (fig. S15), indicating that even in relatively intact biomes, anthropogenic forcing is sufficient to erode specialized functional guilds.

Notably, our projections reveal contrasting stability regimes between anthropogenic and natural anaerobic systems. While natural wetlands exhibit remarkable functional resilience (GFM loss <10%), this hydrological buffering effect structurally collapses under SSP3-7.0 in highly managed paddy soils, evidenced by a striking 23.2% functional contraction despite a 23.0% taxonomic expansion (fig. S15).

Ultimately, these projections reveal that soil archaeal communities are not undergoing conventional biodiversity loss, but rather a global shift toward functional homogenization. This shift is particularly critical for archaea, which host irreplaceable metabolic guilds for Earth’s methane and nitrogen cycles. The observed taxonomic inflation eliminates the metabolic redundancy within these specialized lineages, compromising the structural integrity required to buffer biogeochemical cycles against climate extremes. The global replacement of functionally distinct, specialized archaeal guilds by broadly distributed generalists implies a severe narrowing of functional niche space. Consequently, this dynamic leaves soil ecosystems fundamentally more fragile and significantly reduces their capacity to sustain essential multifunctionality under future global change.

Supplementary Figures

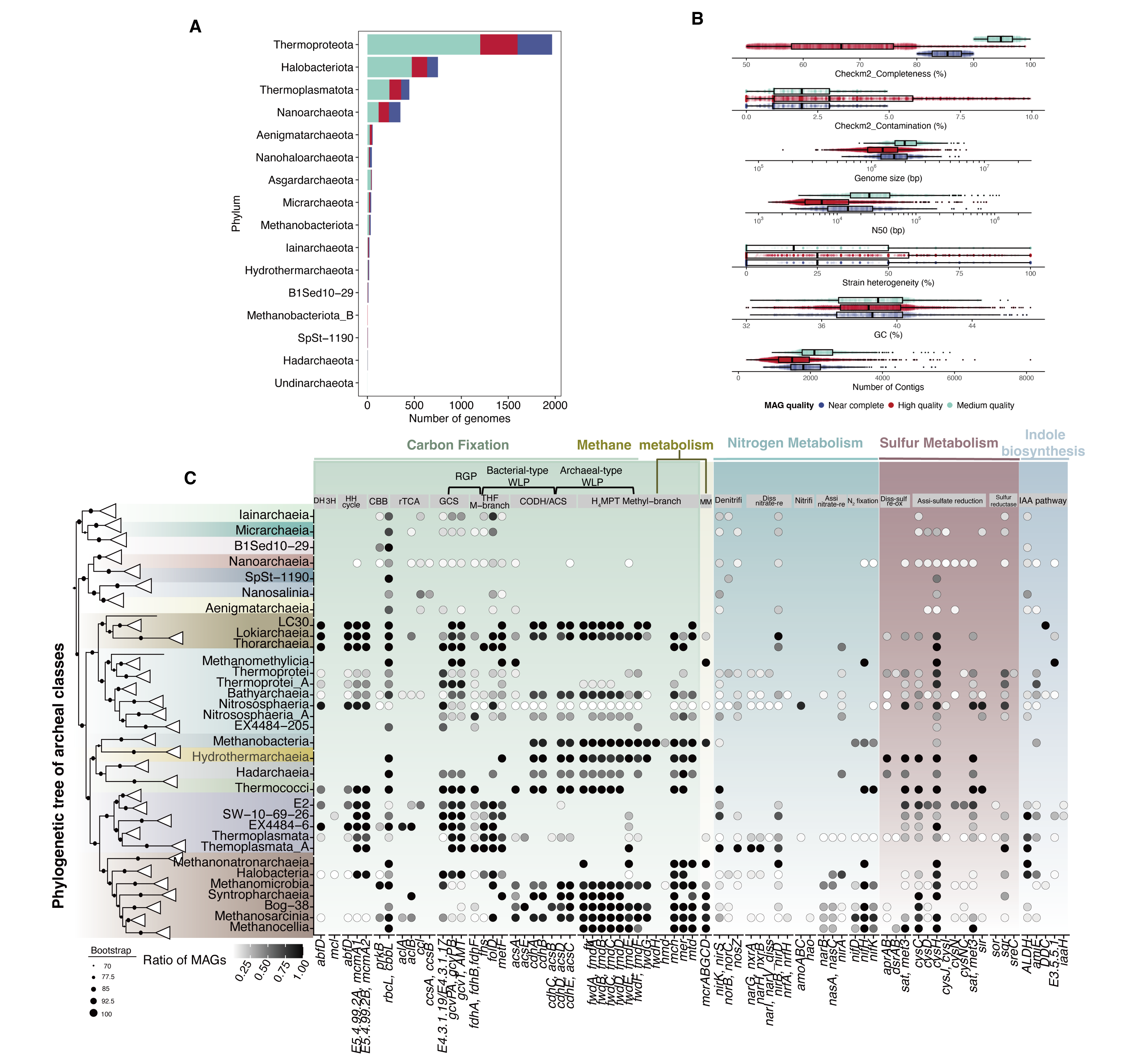

**Fig. S1 Archaeal MAGs reconstructed from soil metagenomics.** (**A**) Quality of archaeal MAGs across phyla. The x-axis represents the number of genomes, and colors indicate different quality tiers based on CheckM2 estimates. Thermoproteota, Halobacteriota, and Thermoplasmatota were the dominant lineages, together accounting for the majority of recovered genomes. (**B**) Boxplot display of different characteristics of 4128 archaeal MAGs (CheckM2 completeness (%) and CheckM2 contamination (%), genome length (bp), N50 (bp), Strain heterogeneity (%), Number of contigs within each MAG, GC content (%)). The MAGs are separated based on their quality ( (medium (n = 2,155 MAGs), high (n = 878 MAGs), and near complete (n = 767 MAGs)). All boxplots include the median line, the box denotes the IQR (25–75%), the whiskers extend to 1.5 × IQR from these percentiles, and outliers are denoted by points >±1.5 × IQR. (**C**) The key functional gene of all functional representative soil archaeal MAGs. The phylogenetic tree includes 1,645 functional representative soil archaeal MAGs (CheckM2 completeness$\geq$80% and CheckM2 contamination$<$5%) and was inferred by iQ-TREE2 with LG+F+R10 chosen according to BIC from 53 archaeal marker proteins implemented in GTDB-Tk (see Methods). Colors on branches indicate 33 archaeal classes. Carbon Fixation Pathways: Dicarboxylate-hydroxybutyrate cycle, 3-Hydroxypropionate bi-cycle, Hydroxypropionate-hydroxybutylate cycle, Calvin-Benson-Bassham (CBB) cycle, Reductive Tricarboxylic Acid (rTCA) cycle, and Reductive Glycine Pathway (RGP) composed by glycine cleavage system (GCS) and tetrahydrofolate (THF) methyl branch, and the Bacterial-type and Archaeal-type Wood-Ljungdahl Pathways (WLPs), which involve the carbon monoxide dehydrogenase/acetyl-CoA synthase (*CODH/ACS*) complex and the THF methyl branch, as well as the *CODH/ACS* and Tetrahydromethanopterin (H_4_MPT) methyl branch, respectively. Nitrogen Metabolism: Denitrification, Dissimilatory nitrate reduction, Nitrification, Assimilatory nitrate reduction, and Nitrogen fixation. Sulfur Metabolism: Dissimilatory sulfate reduction and oxidation, Assimilatory sulfate reduction, and Sulfur reductase activity. Indole Metabolism: Indole-3-acetic acid (IAA) biosynthesis pathway. The bar represents the key gene prevalence in metagenomic and metatranscriptomic data.

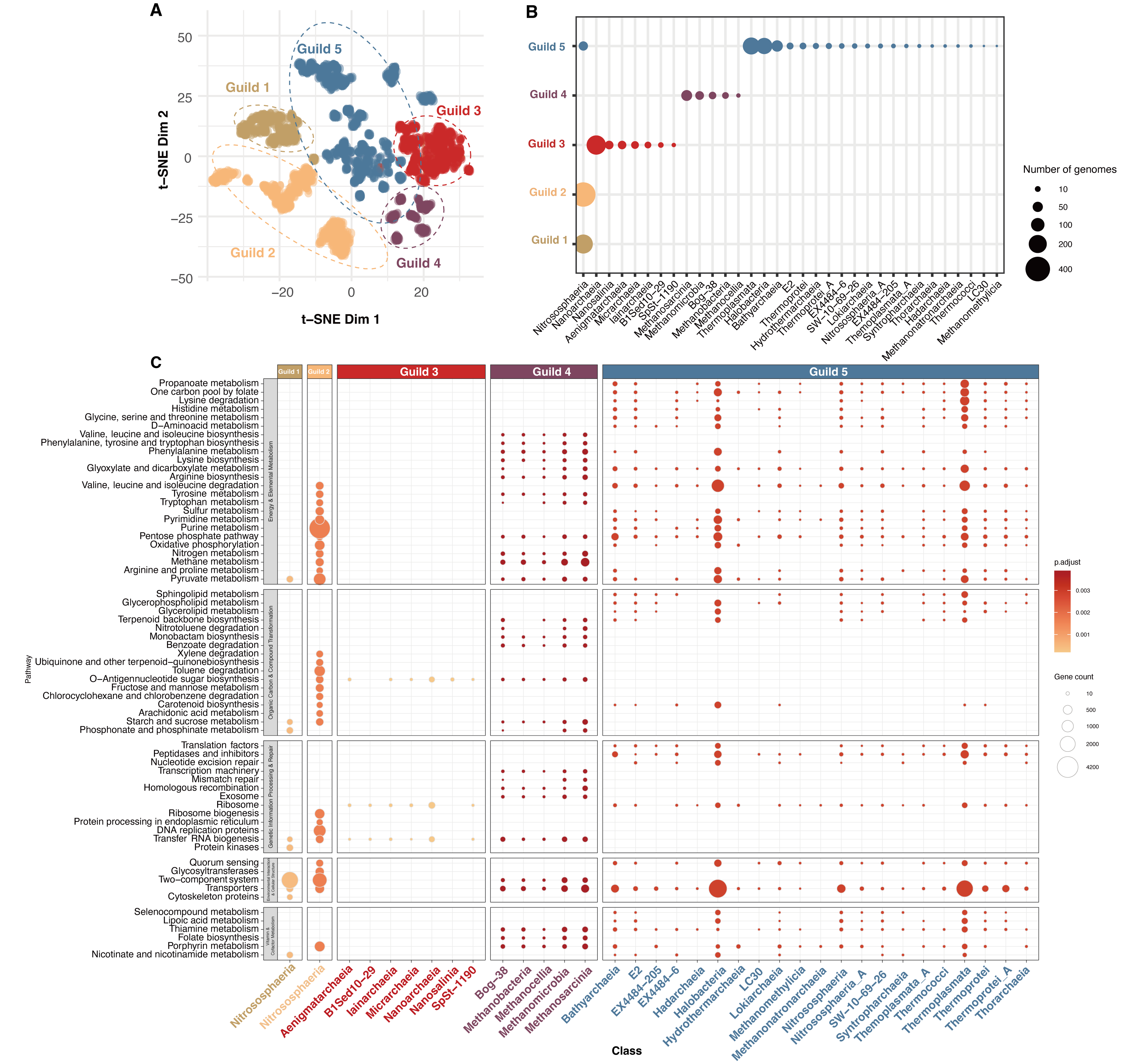

**Fig. S2 Functional clustering, taxonomic composition and metabolic profile of global soil archaeal functional guilds.** (**A**) The two-dimensional t-SNE projection was generated from a pairwise distance matrix of KEGG Orthology (KO) profiles derived from the functional representative soil archaeal MAGs. Each point represents an individual MAG, colored according to its assigned functional guild. The clear separation of the five guilds in the reduced-dimensional space indicates that genomes self-organize into cohesive groups based on their functional potential, supporting the guild framework used in this study. The dashed ellipses represent 95% confidence intervals. (**B**) Taxonomic distribution and number of genomes of archaeal classes among five functional guilds. (**C**) Guild-specific pathway enrichment underscores ecological partitioning. Significantly enriched metabolic pathways (FDR < 0.05) across archaeal functional guilds. Each guild exhibits a unique enzymatic toolkit, from energy metabolism to information processing, defining its specific role in soil biogeochemical cycling.

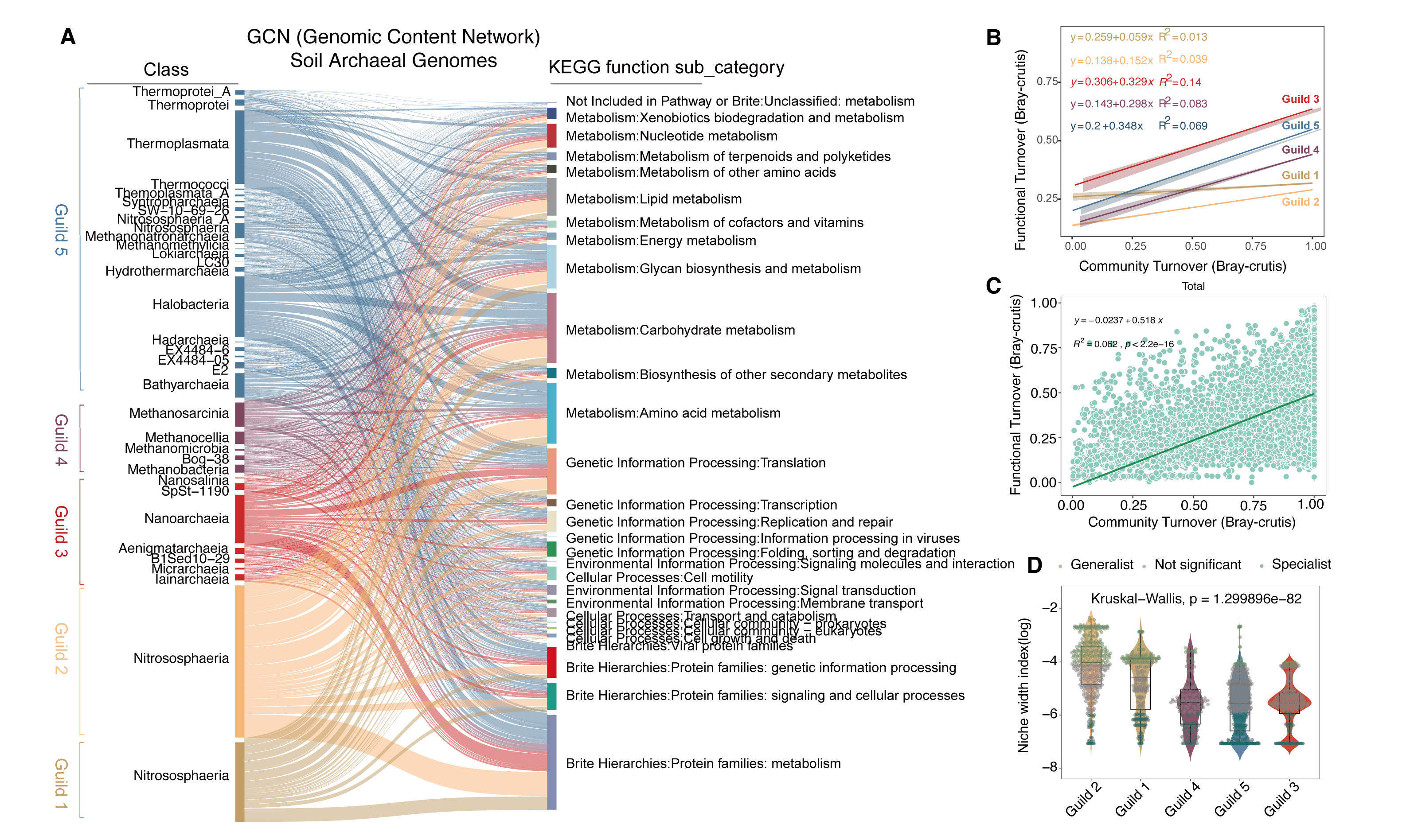

**Fig. S3. (A)** Genomic ontent Network Reveals Functional Architecture of Archaeal Guilds. Bipartite network analysis depicting functional linkages between archaeal taxonomic groups (class level) and KEGG metabolic pathways, based on 1,645 soil archaeal MAGs. Node sizes reflect average genome size per taxonomic group, edge thickness scales with KO abundance normalized by genomic occurrence. **(B)** Relationship between taxonomic and functional dissimilarities for the five guilds. Solid lines and shaded areas represent linear regressions and 95% confidence intervals, respectively. **(C)** Relationship between taxonomic and functional dissimilarities for the total archaeal assemblage**.** (**D**) Niche width of the five guilds quantified using Levin’s index**.**

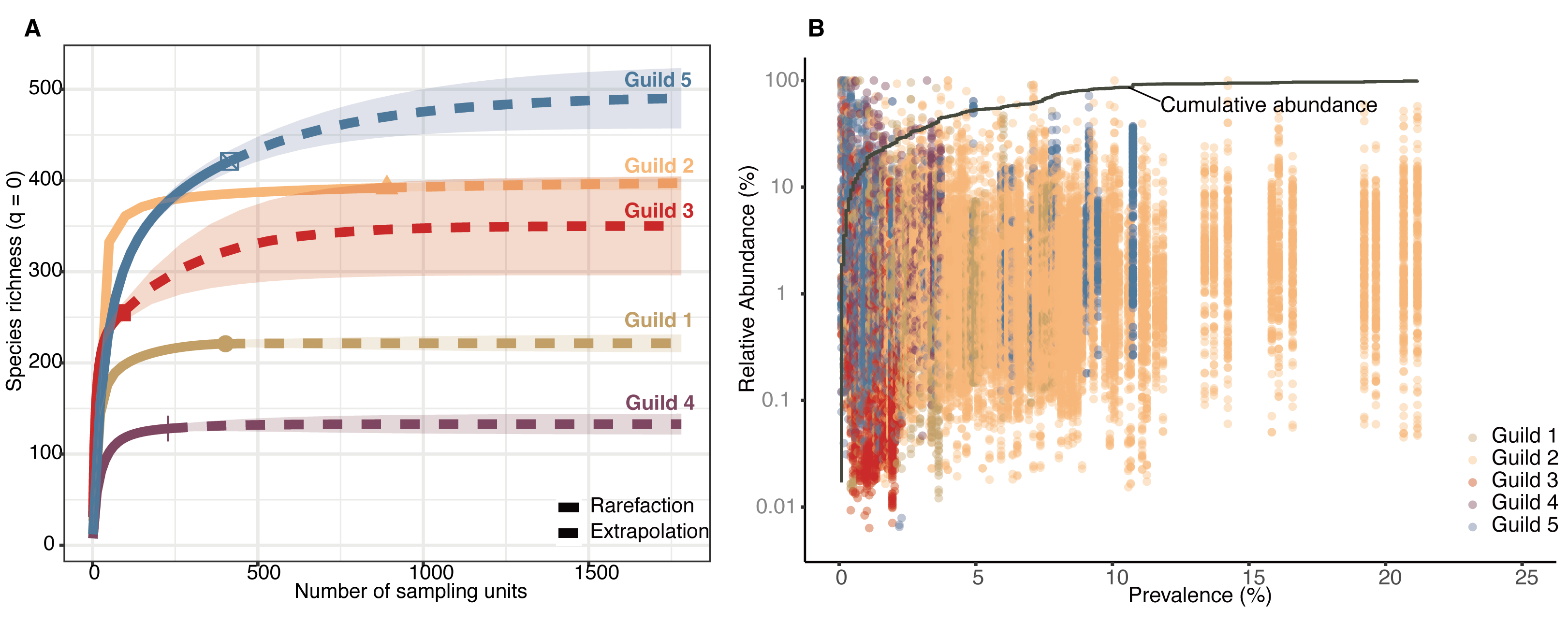

**Fig. S4 Genome recovery saturation and prevalence–abundance patterns across soil archaeal functional guilds. (A) Rarefied (solid lines) and extrapolated (dashed lines; Chao2 estimator) archaeal species richness projected to 126-374 samples for each functional cluster. We predict that we have detected 96 to 99% of archaeal genome species,** indicating that archaeal genome recovery approached saturation within each guild. (**B**) Distribution of global soil archaeal MAGs guilds according to their relative prevalence and abundance (data S6). Each point represents an individual MAG and is coloured according to its functional guild. Prevalence was calculated as the proportion of soil samples in which a MAG was detected, whereas relative abundance represents the proportion of metagenomic reads assigned to that MAG within a sample.

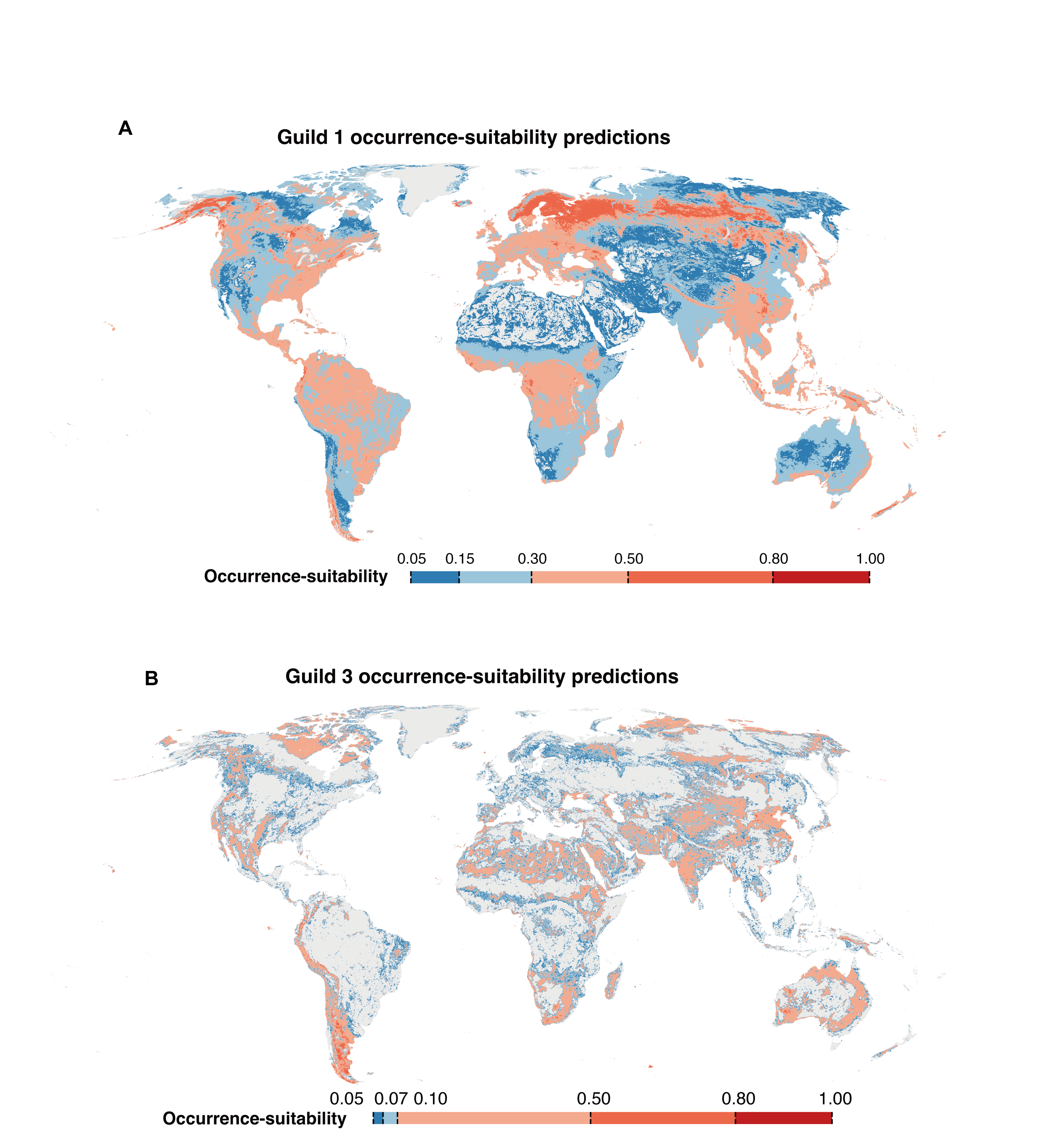

**Fig. S5 Global occurrence-suitability predictions for scale-limited archaeal guilds. Predicted occurrence suitability for Guild 1 (A) and Guild 3 (B) was estimated using random-forest classifiers trained on detected versus non-detected samples.** Colour gradients indicate predicted occurrence suitability, from low (blue) to high (red), and should be interpreted as relative environmental suitability rather than observed local abundance. Selected models achieved cross-validated area under the receiver operating characteristic curve/true skill statistic values of 0.739/0.379 for Guild 1 and 0.774/0.552 for Guild 3 under biome-stratified ten-fold cross-validation. Grey areas indicate environmentally extrapolated grid cells where the ridge-regularized Mahalanobis distance, calculated in the standardized space of the final model predictors, exceeded the theoretical chi-square 0.90 threshold for the corresponding number of predictors.

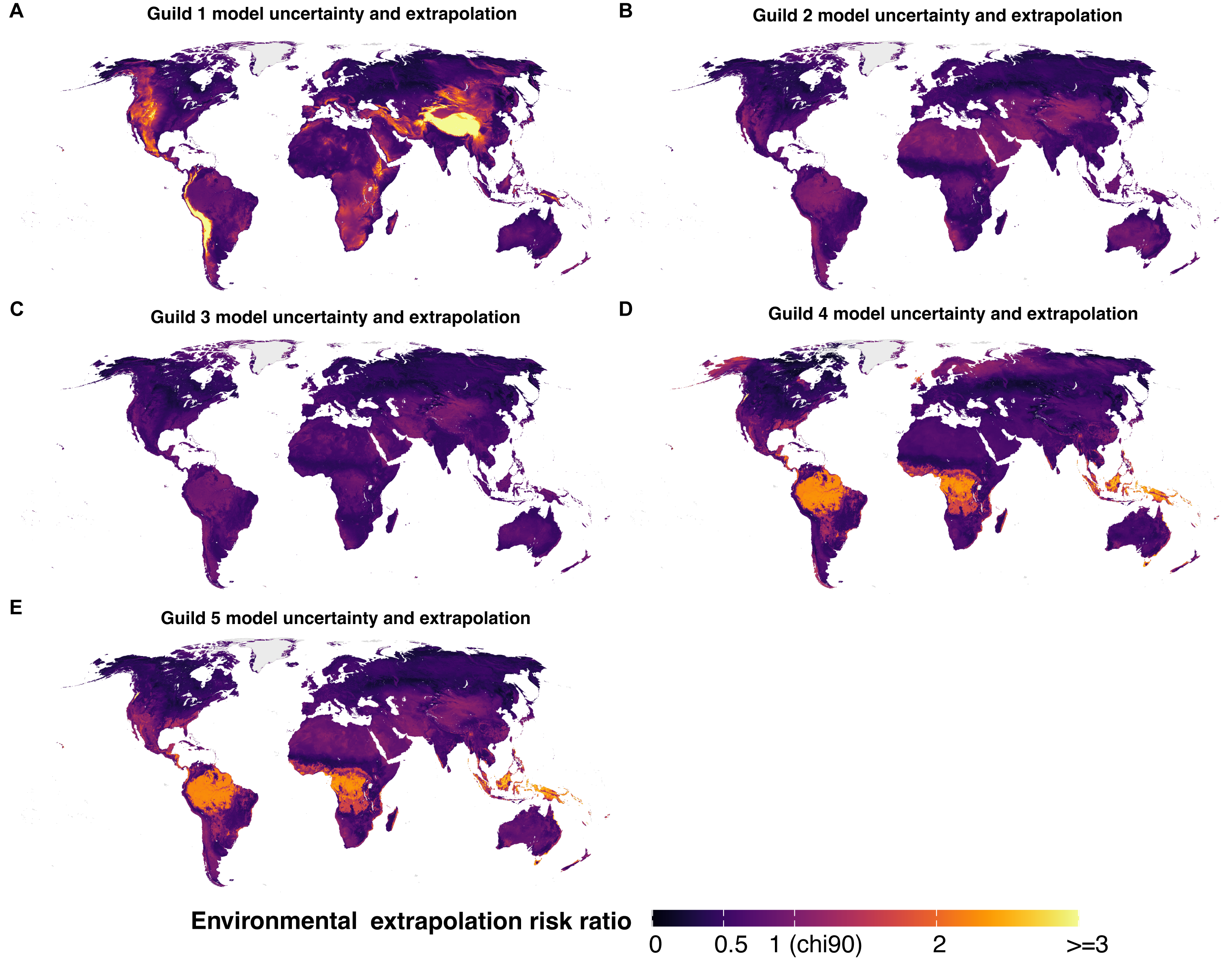

**Fig. S6 Environmental extrapolation risk for global predictions of five archaeal functional guilds.** (**A–E**) Maps show the continuous environmental extrapolation-risk ratio for Guilds 1–5, respectively. The ratio was calculated as the ridge-regularized Mahalanobis distance of each grid cell in standardized predictor space divided by the theoretical chi-square 0.90 distance threshold for the corresponding number of final predictors. A value of 1 (labelled “chi90”) marks the boundary of the 90% training-environment envelope, whereas values greater than 1 indicate increasingly extrapolative environmental conditions. Colours range from low risk (dark purple) to high risk (yellow), with values of 3 or greater shown in the upper colour class. White areas indicate ocean or unavailable environmental data. These layers quantify environmental representativeness and should not be interpreted as prediction uncertainty or guild abundance.

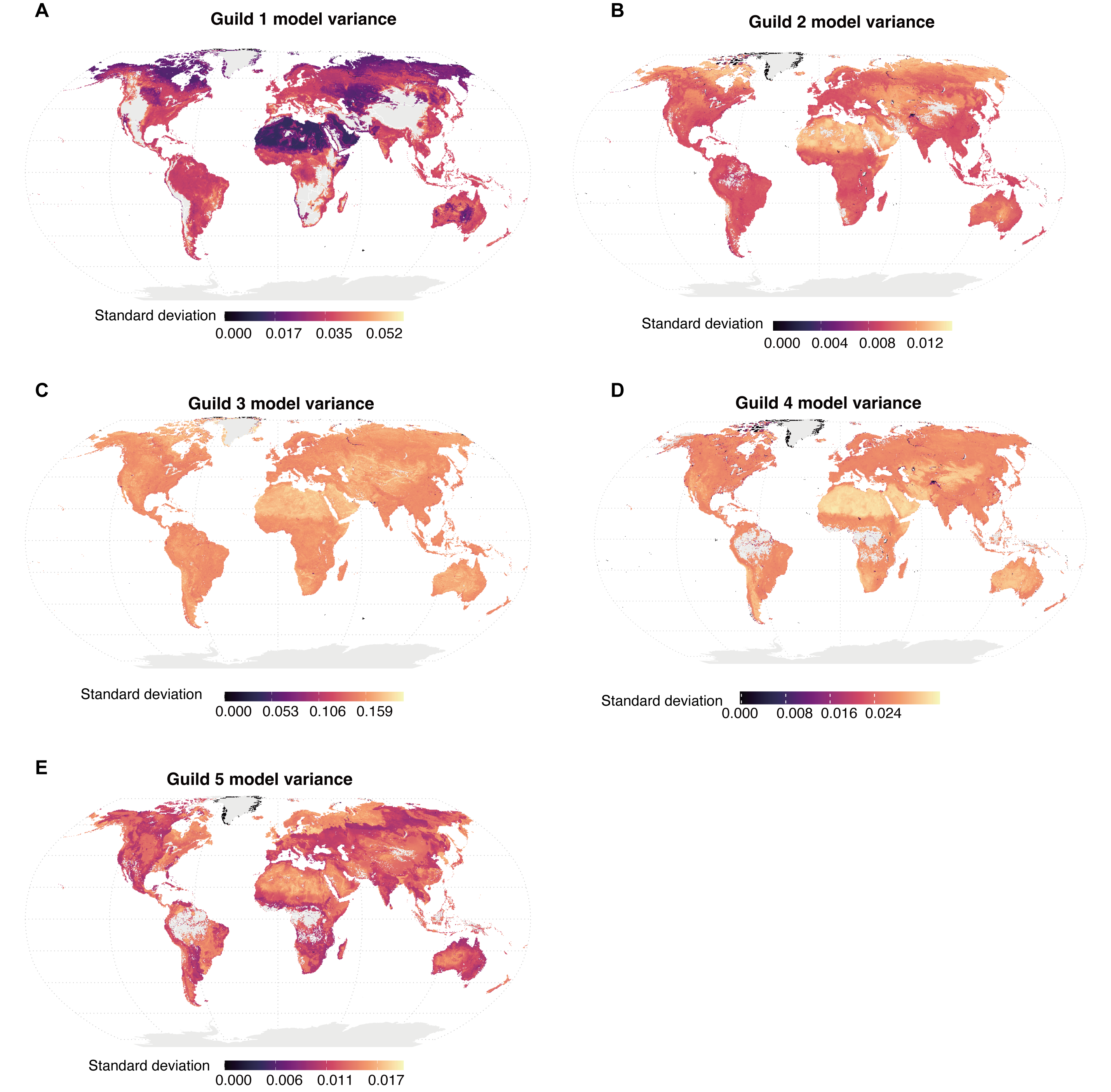

**Fig. S7 Spatial patterns of prediction uncertainty for global archaeal functional guild abundance models.** Maps show the pixel-level standard deviation (SD) across stratified bootstrap random-forest predictions of continuous abundance under current environmental conditions for the five archaeal functional guilds. Colours indicate prediction uncertainty from low (dark purple) to high (yellow). Colour scales are independently defined for each guild; uncertainty should therefore be compared spatially within, rather than quantitatively among, guilds.

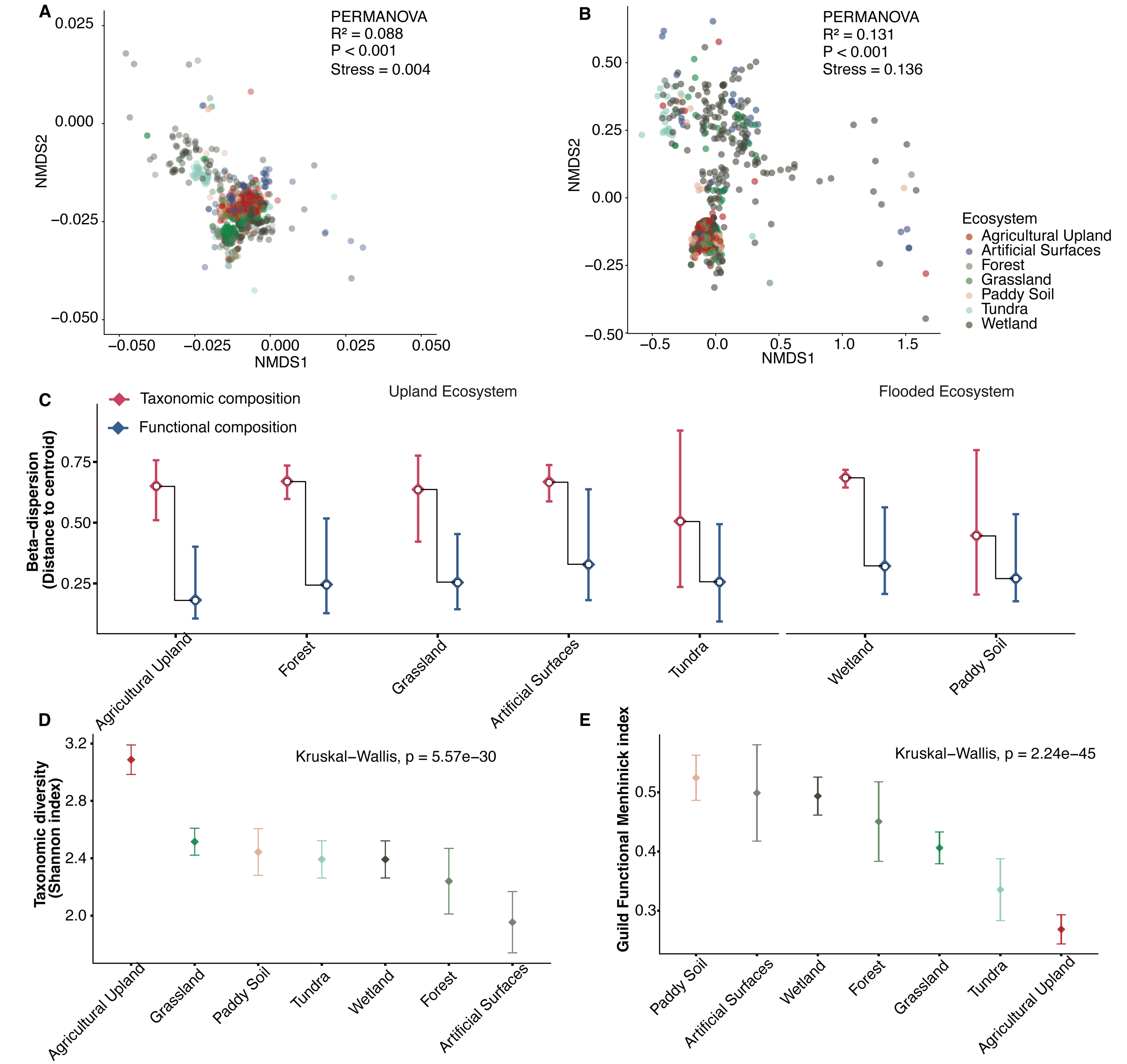

**Fig. S8 Taxonomic and functional composition of soil archaeal communities across global ecosystems.** (**A, B**) NMDS ordinations based on archaeal taxonomic and functional compositions, respectively. Ecosystem differences were evaluated using PERMANOVA (999 permutations). (**C**) β-dispersion analysis showing the variability of archaeal taxonomic and functional compositions among ecosystems. Distance to centroid represents within-group community dispersion. (**D, E**) Taxonomic diversity (Shannon index) (**D**) and functional guild diversity (Guild Functional Menhinick index) (**E**) across global ecosystems. Error bars represent 95% confidence intervals (p < 0.001).

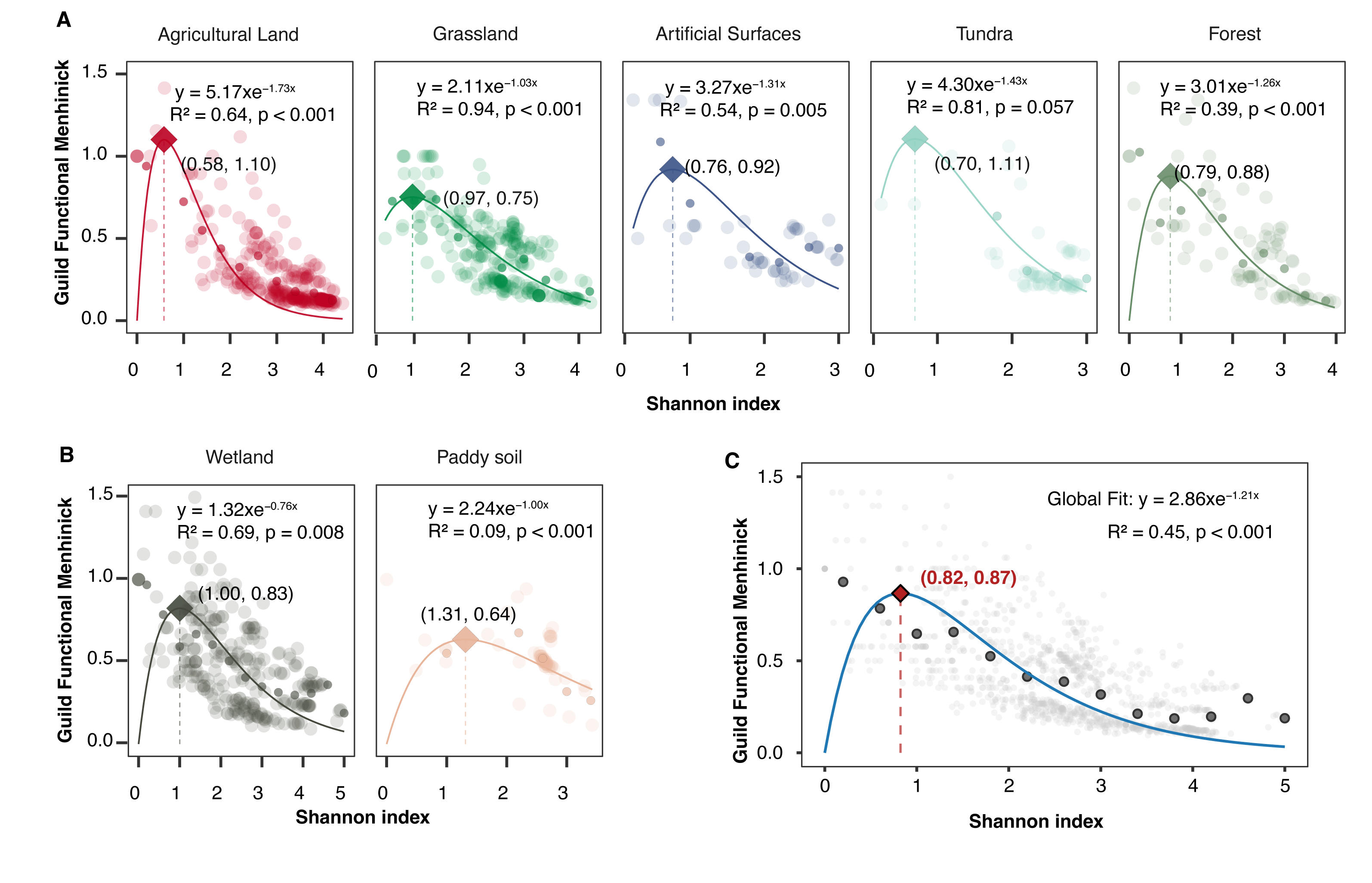

**Fig. S9 (A and B) Ecosystem-specific relationships between taxonomic diversity (TD) and functional guild diversity across agricultural land, grassland, artificial surfaces, tundra, forest, wetland and paddy soil.** Each point represents one sampling observation, with colours denoting ecosystem type. Solid curves represent non-linear model fits based on the Ricker population kinetics framework (y =$a\cdot x\cdot e^{-b\cdot x}$($a>0,b>0)$) (see Methods). (**C**) Pooled nonlinear relationship between taxonomic diversity (TD) and functional guild diversity across all soil observations. The mathematical peak of each curve denotes the ecosystem-specific ecological threshold (*TD_threshold_*). Values below this threshold lie on the increasing part of the fitted relationship, whereas values above it lie on its declining part, indicating a model-predicted reduction in functional guild diversity at high TD. Equations, coefficients of determination (R²) and P values for the nonlinear fits are shown in each panel.

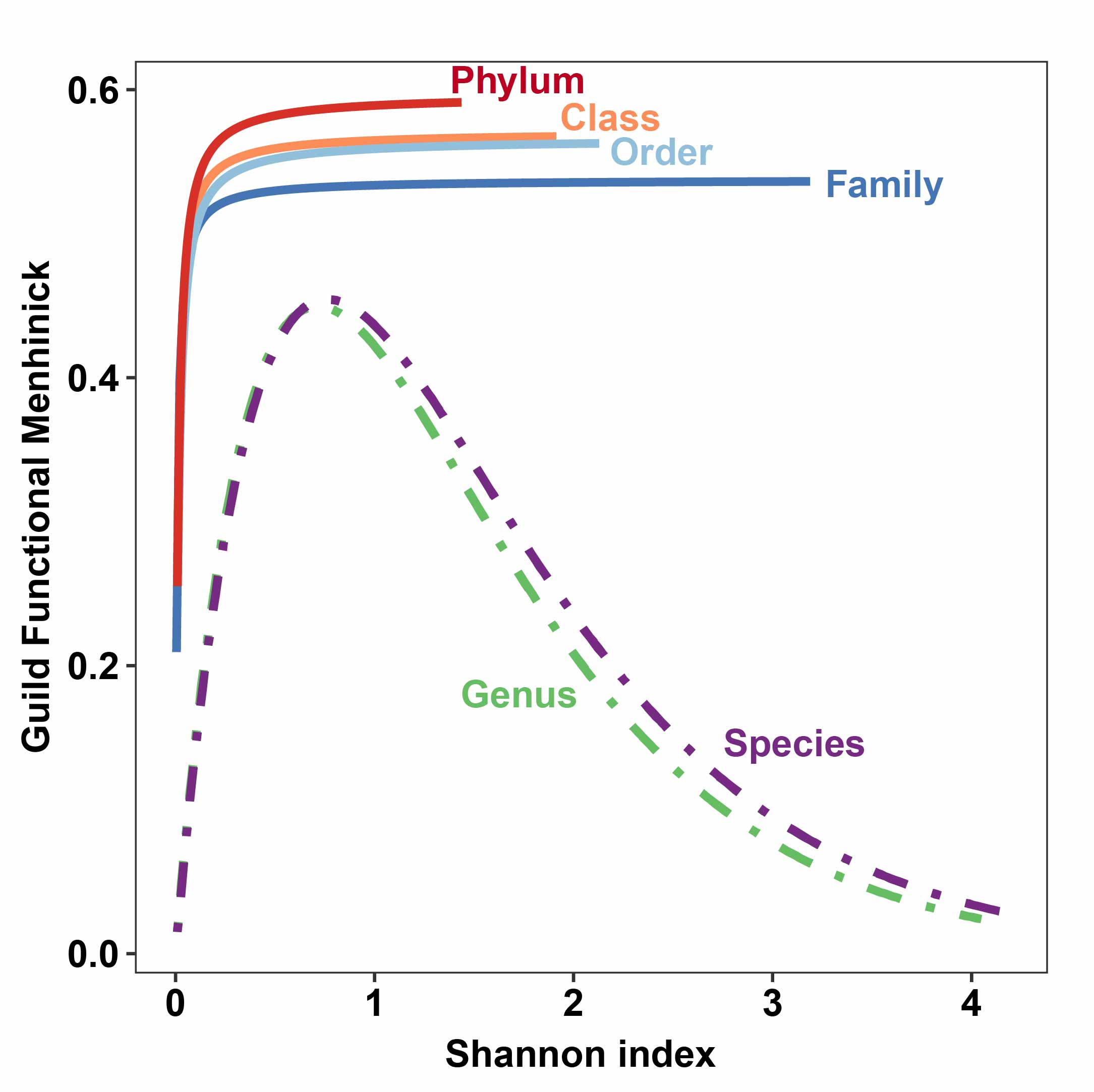

**Fig. S10 Taxonomic-scale dependence of the fitted relationship between taxonomic diversity and functional guild diversity.** Curves show fitted responses calculated at phylum, class, order, family, genus and species levels. Colours and line types identify taxonomic ranks.

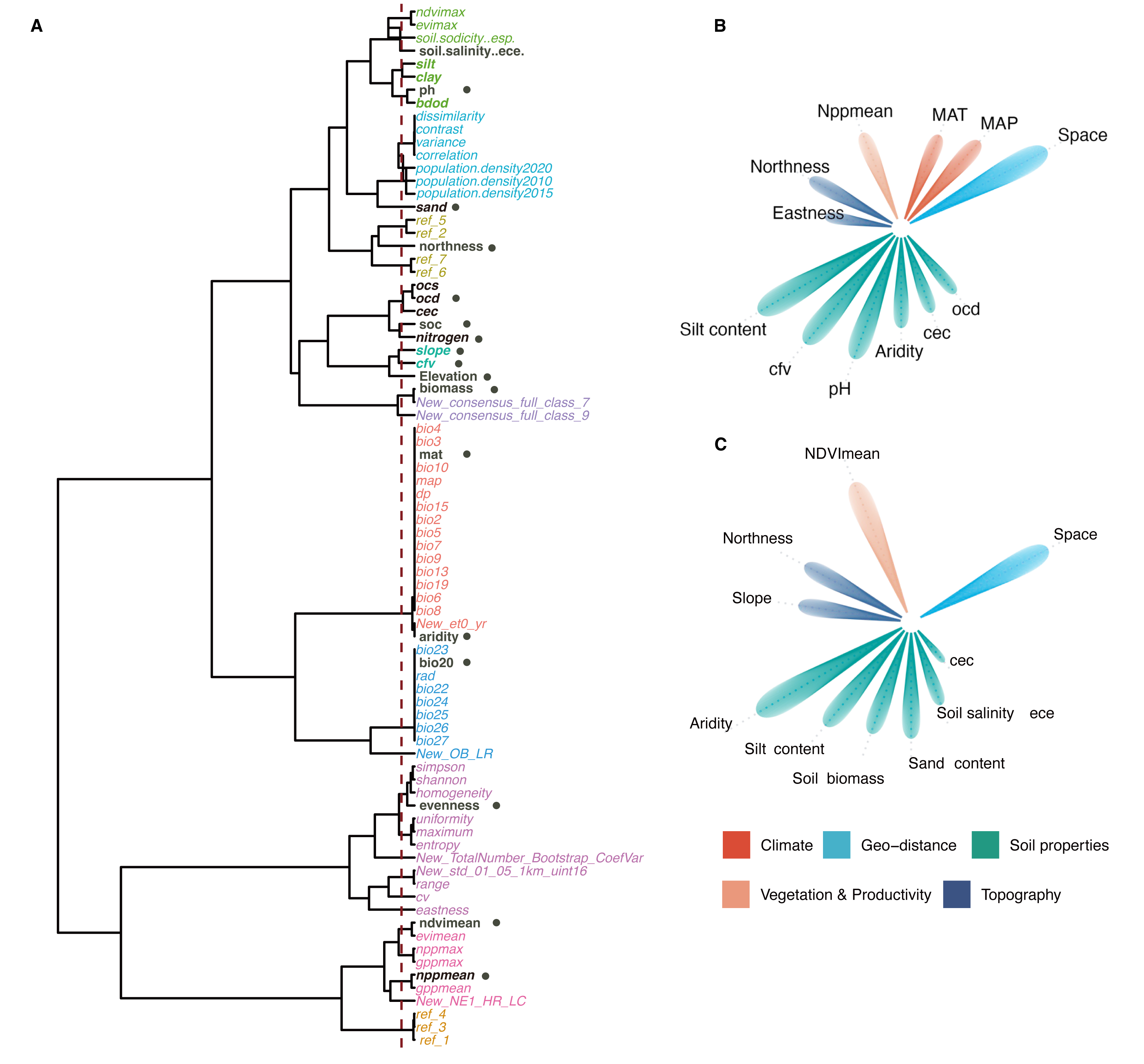

**Fig. S11 Environmental drivers shaping taxonomic and functional diversity thresholds of soil archaea.** (**A**) Clustering tree of environmental covariates (main effects circled with a red box). Deviance of environmental drivers explained by db-RDA models for the TD (**B**) and GFM (**C**). All the drivers displayed were significant threshold responses (FDR < 0.05, Benjamini–Hochberg). Environmental predictors included aridity index (aridity), soil bulk density (Bulk density), soil cation exchange capacity (Cation exchange capacity of soil), volumetric fraction of coarse fragments (Coarse fragments volumetric), clay content with particle size of 0–2 μm (Clay content), soil total nitrogen content (Total nitrogen), soil organic carbon content (Soil organic carbon content), soil pH measured in H₂O and multiplied by 10 (Soil pH × 10 in H₂O), sand content (Sand content), silt content (Silt content), soil organic carbon density (Soil organic carbon density), digital elevation model-derived elevation (New_dem), terrain eastness (New_eastness), landscape evenness at 1-km resolution (New_evenness), mean annual predicted soil electrical conductivity of the saturation extract from 1980 to 2018 (New_ECe), mean annual predicted exchangeable sodium percentage from 1980 to 2018 (New_ESP), mean normalized difference vegetation index (New_NDVImean), terrain northness (New_northness), mean net primary productivity (New_Nppmean), organic carbon stock (New_ocs), terrain slope (New_slope), soil microbial biomass at 1-km resolution (New_soilbiomass), mean annual temperature (MAT) and mean annual precipitation (MAP).

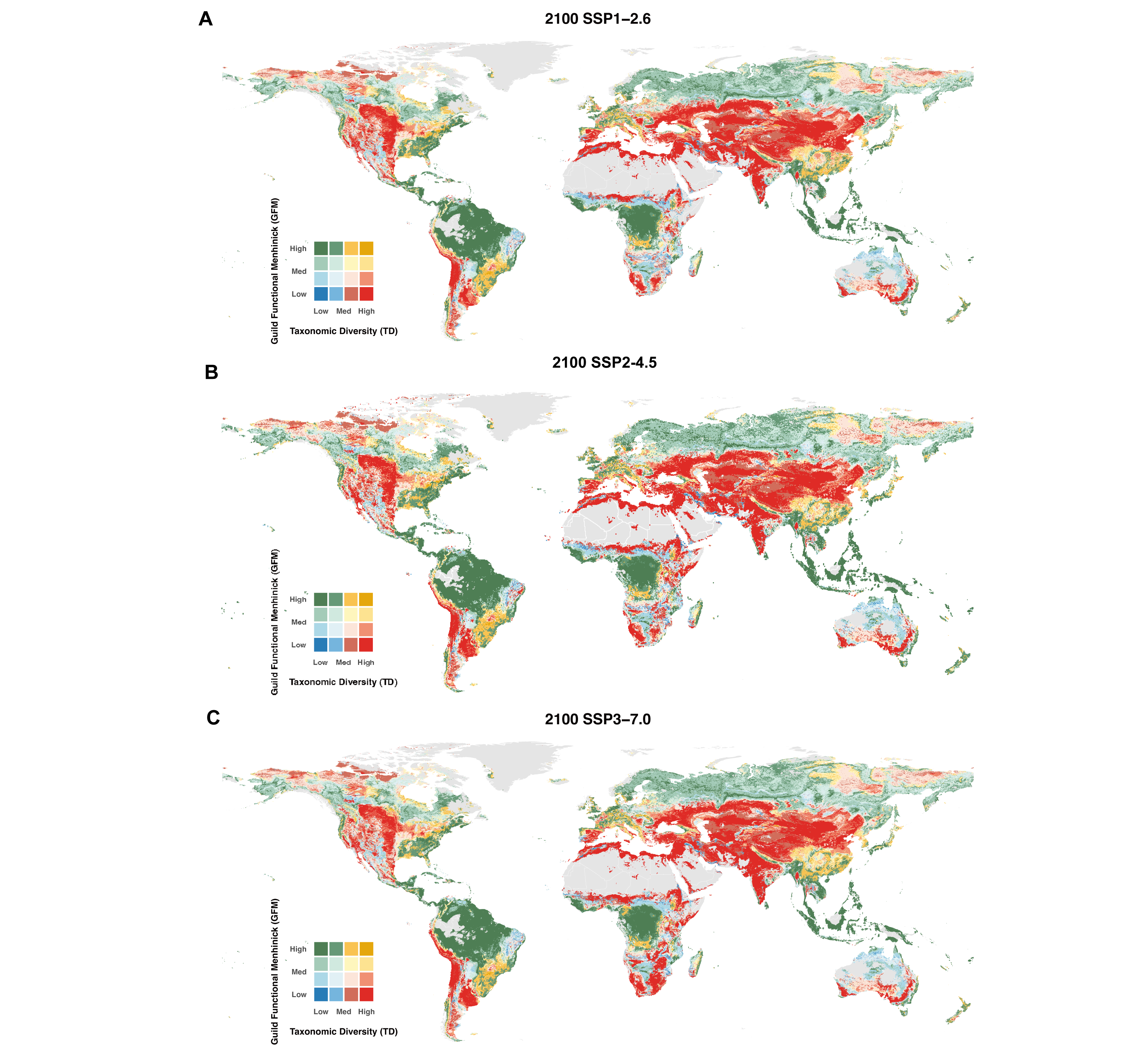

**Fig. S12 Predicted global shifts in soil archaeal diversity and functional organization under future climate scenarios.** (**A**) Global biogeography prediction of the 2100 TD and GFM under SSP2-4.5. (**B**) Global biogeography prediction of the 2100 TD and GFM under SSP1-2.6; (**C**) Global biogeography prediction of the 2100 TD and GFM under SSP3-7.0. Grey areas indicate environmentally extrapolated grid cells where the ridge-regularized Mahalanobis distance, calculated in the standardized space of the final model predictors, exceeded the theoretical chi-square 0.90 threshold for the corresponding number of predictors.

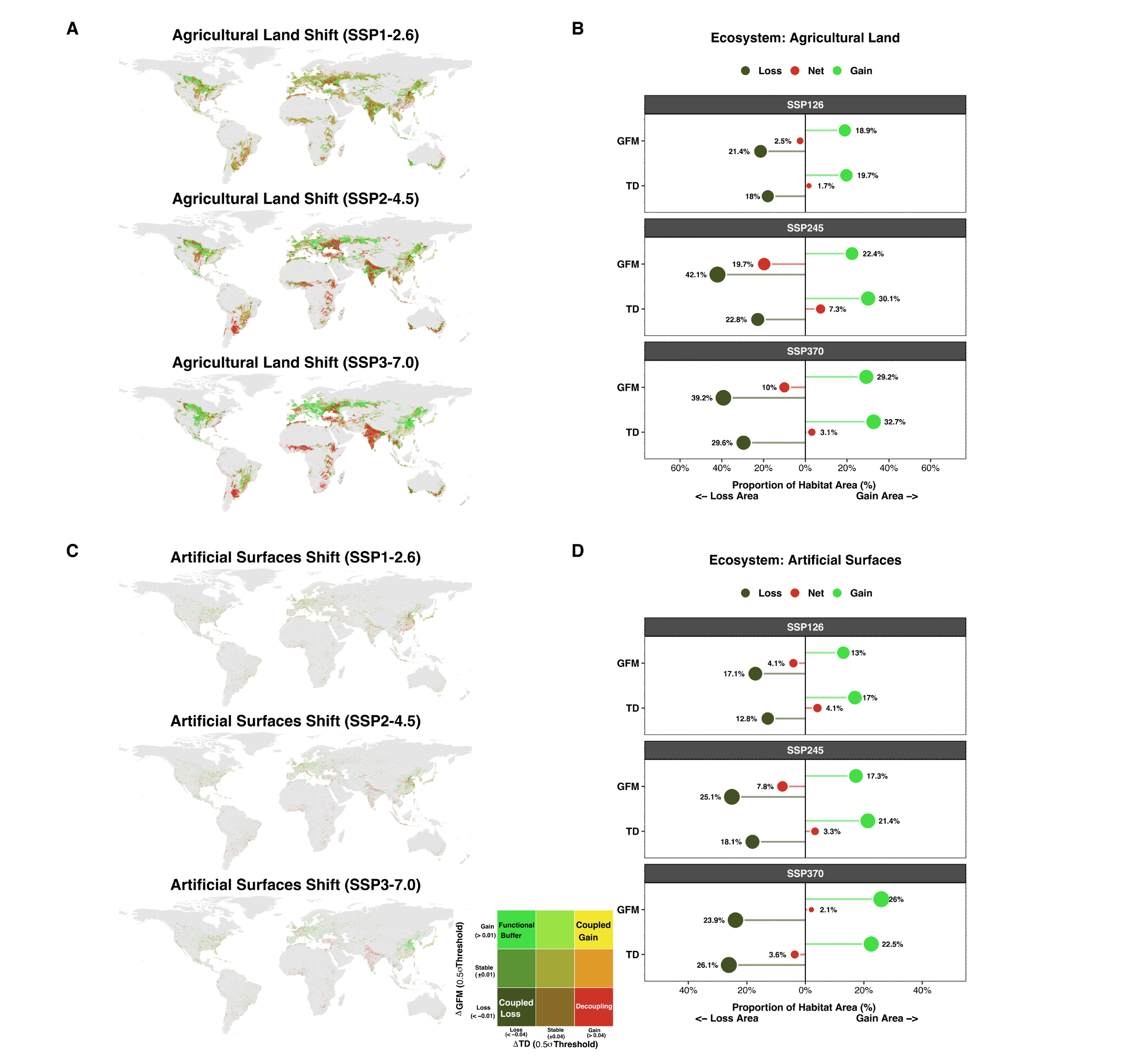

**Fig. S13 Projected impacts of anthropogenic land-use change on soil archaeal taxonomic and functional diversity under future scenarios. (a and c)** Anthropogenic ecosystems projections predicted changes in TD and GFM of agricultural land (**A**) and artificial surfaces (**C**) by 2100 under three shared socioeconomic pathways. (**b and d)** Corresponding quantitative assessments of global area changes in agricultural land (**B**) and artificial surfaces (**D**) under SSP1-2.6, SSP2-4.5, and SSP3-7.0. Diverging bar charts quantify the proportion of global land area experiencing gross spatial expansion (Gain, green) and contraction (Loss, dark green). Red bars denote the net percentage change. Changes in Guild Functional Menhinick ($\Delta$GFM) and Taxonomic Diversity ($\Delta$TD) are categorized using a 0.5$\sigma$ threshold. Variations within $\pm$0.5 standard deviations ($\sigma$) of the baseline are defined as 'Stable', whereas changes exceeding this range are classified as Gain or Loss.

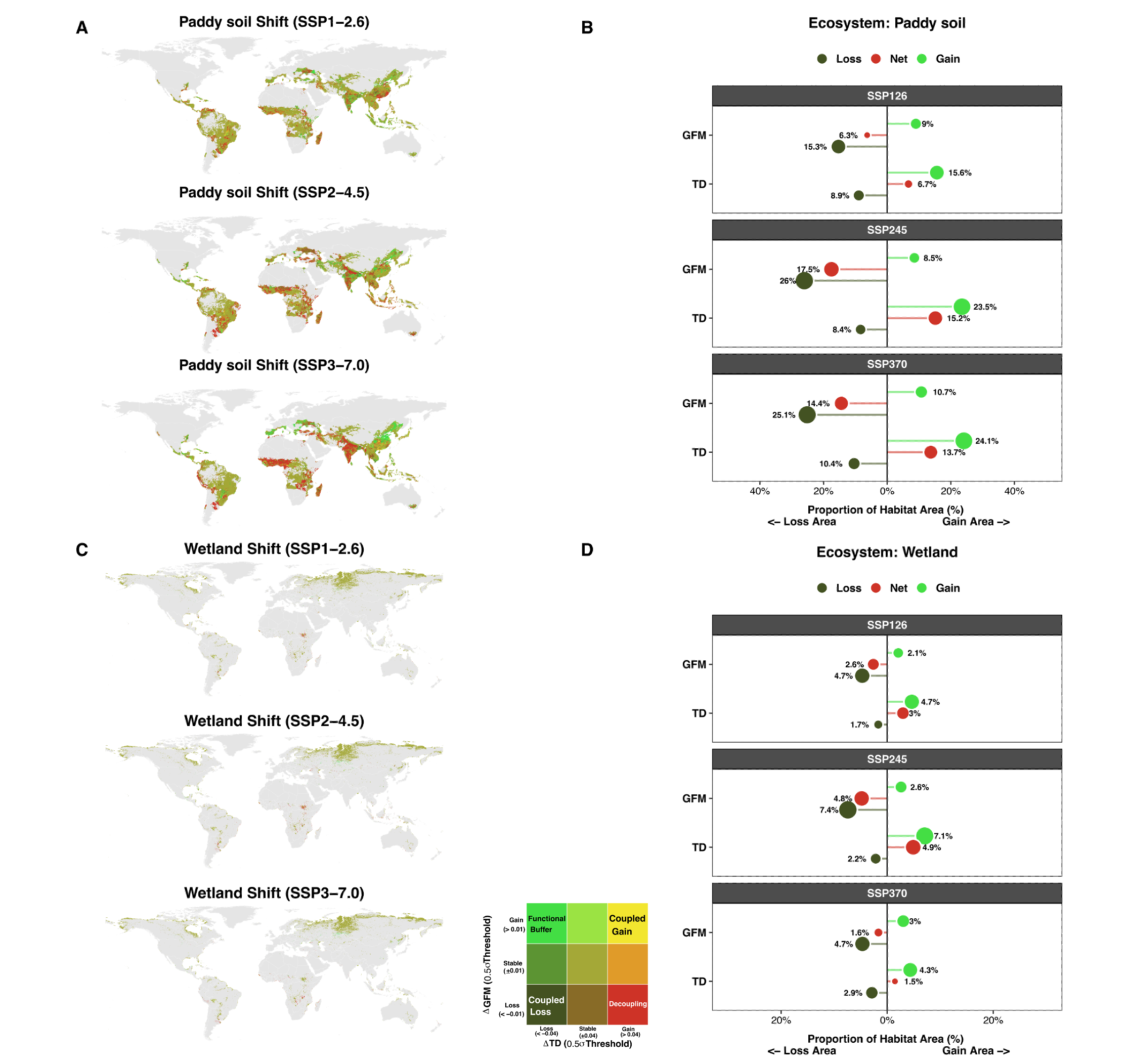

**Fig. S14 (A and C)** Bivariate spatial projections detailing the predicted changes in TD and GFM of paddy soil (**A**) and wetland (**C**) by 2100 under three shared socioeconomic pathways. (**B and D**) Corresponding quantitative assessments of global area changes in paddy soil (**B**) and wetland (**D**) under SSP1-2.6, SSP2-4.5, and SSP3-7.0. Diverging bar charts quantify the proportion of global land area experiencing gross spatial expansion (Gain, green) and contraction (Loss, dark green). Red bars denote the net percentage change. Changes in Guild Functional Menhinick ($\Delta$GFM) and Taxonomic Diversity ($\Delta$TD) are categorized using a 0.5$\sigma$ threshold. Variations within $\pm$0.5 standard deviations ($\sigma$) of the baseline are defined as 'Stable', whereas changes exceeding this range are classified as 'Gain' or 'Loss'.

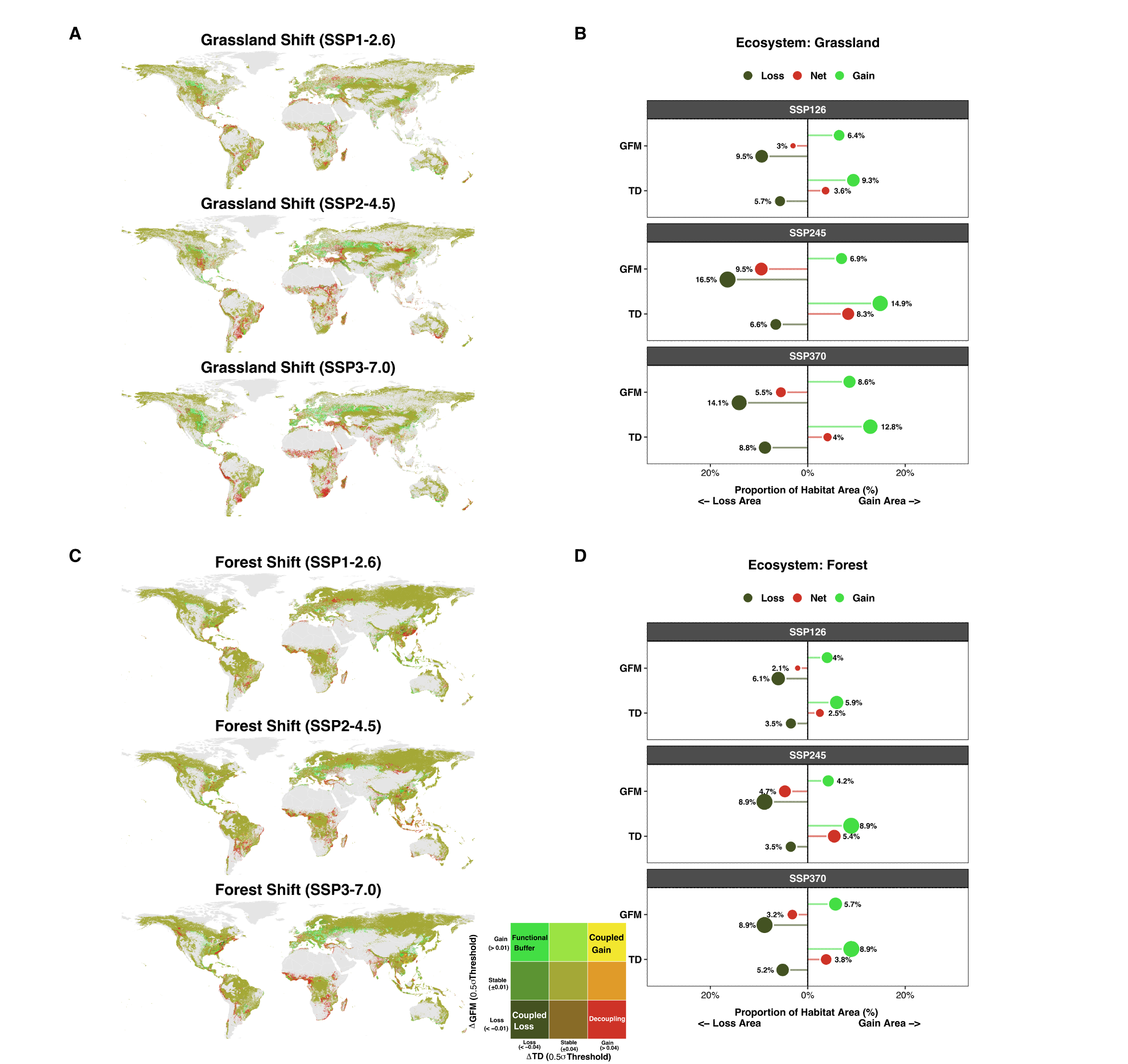

**Fig. S15** (**A and C**) Bivariate spatial projections detailing the predicted changes in TD and GFM of grassland(**A**) and forest (**C**) by 2100 under three shared socioeconomic pathways. (b and d) Corresponding quantitative assessments of global area changes in paddy soil (**B**) and wetland (**D**) under SSP1-2.6, SSP2-4.5, and SSP3-7.0. Diverging bar charts quantify the proportion of global land area experiencing gross spatial expansion (Gain, green) and contraction (Loss, dark green). Red bars denote the net percentage change. Changes in Guild Functional Menhinick ($\Delta$GFM) and Taxonomic Diversity ($\Delta$TD) are categorized using a 0.5$\sigma$ threshold. Variations within $\pm$0.5 standard deviations ($\sigma$) of the baseline are defined as Stable, whereas changes exceeding this range are classified as Gain or Loss.

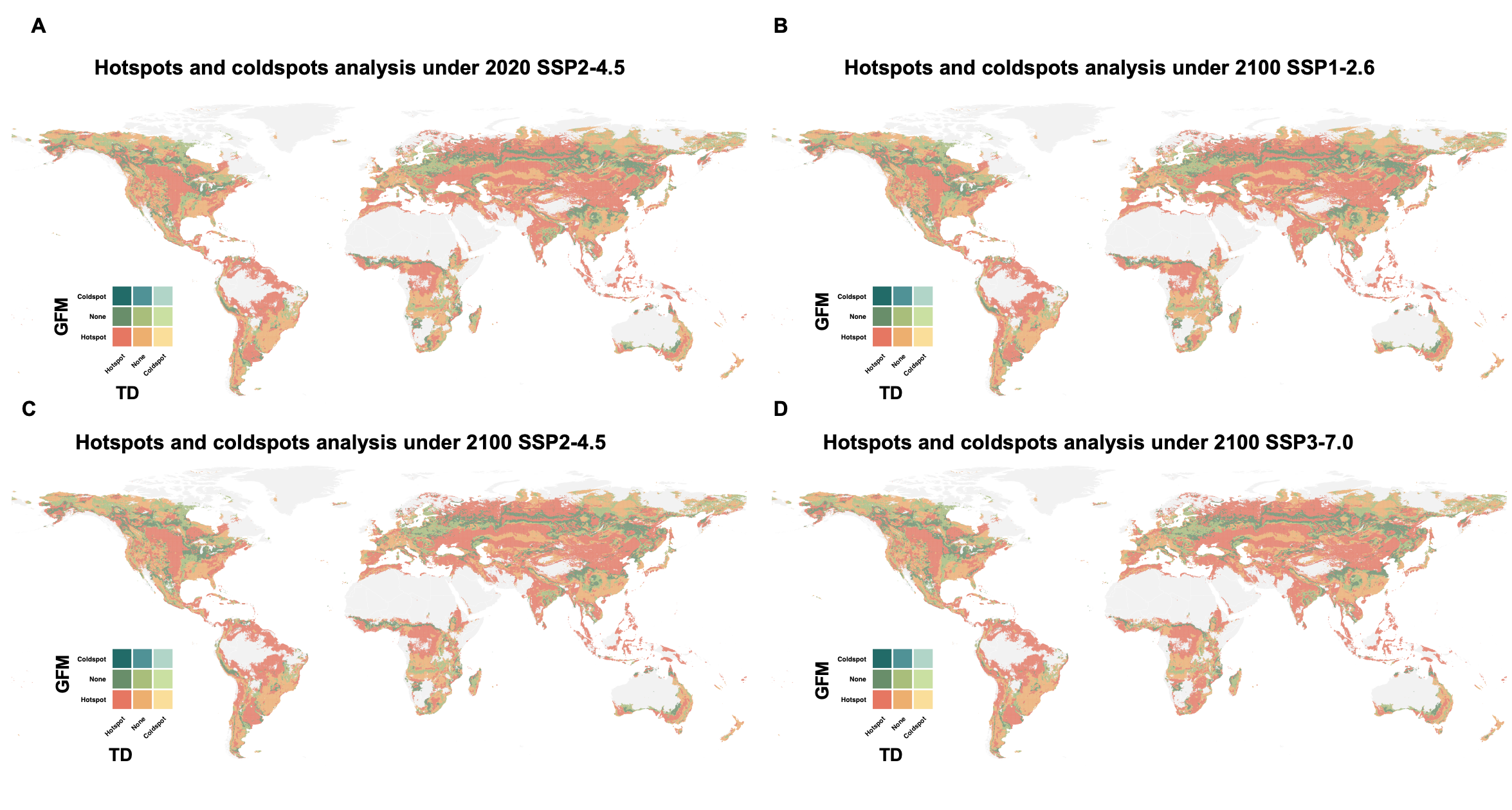

**Fig. S16 Hotspot and coldspot maps for TD and GFM.** The Getis-Ord Gi* statistic was calculated for each location (0.25x0.25 deg pixel size). The resulting z-scores were used to estimate if a given location has statistically high or low values and if these values are spatially clustered. This is done by assessing each location within the context of neighbouring locations. Statistically significant positive z-scores indicate clustering of high values (hotspot), and statistically significant negative z-scores indicate clustering of low values (coldspot). Values are plotted for both positive (Hotspots), non-significant (None), and negative (Coldspots) confidence levels under different scenarios. Values for both positive (hotspots) and negative (coldspots) 99%, 95%, and 90% confidence levels are deposited in Figshare (https://doi.org/10.6084/m9.figshare.32012226).

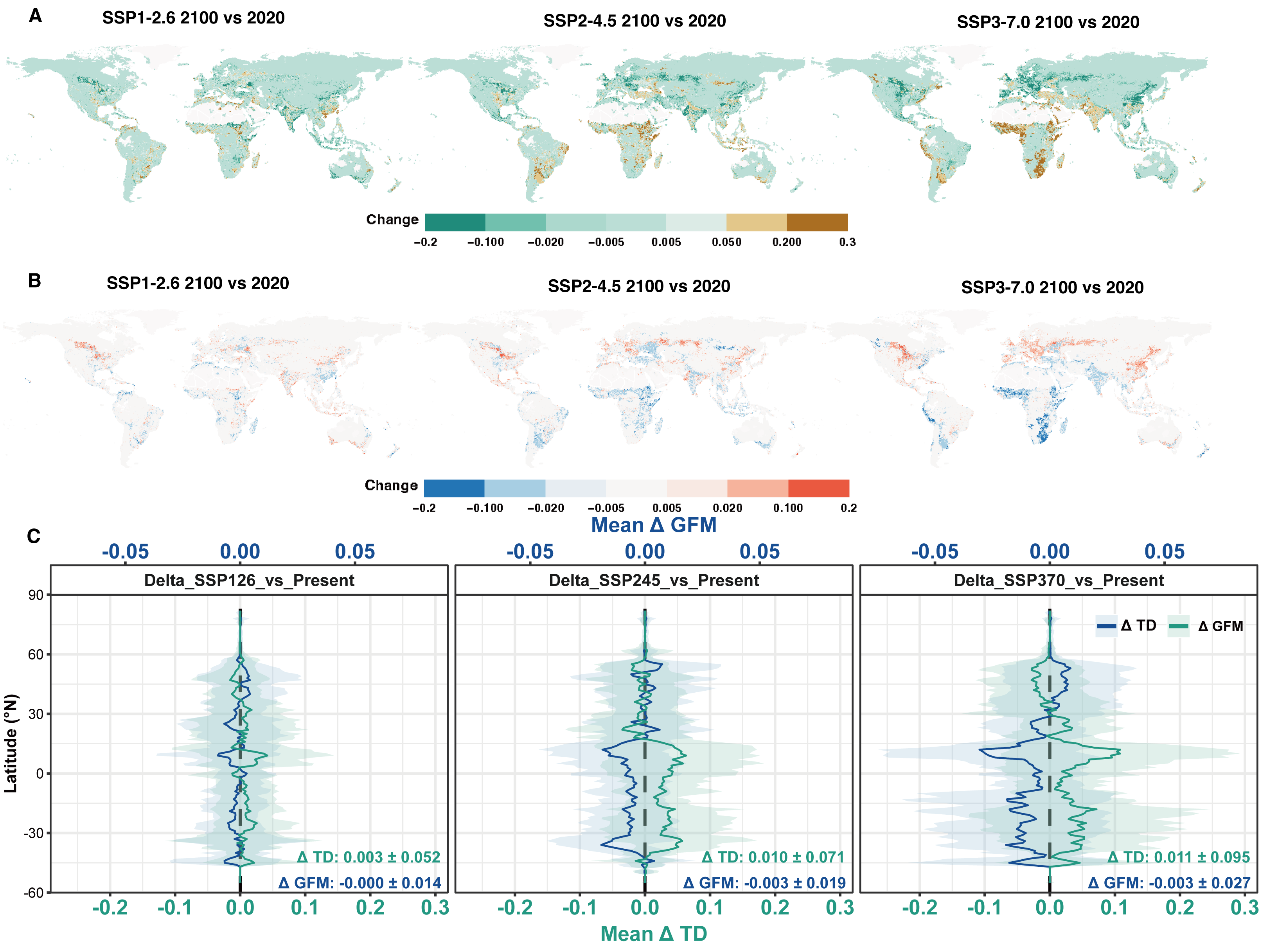

**Fig. S17** (**A**) and (**B**) Bivariate spatial projections detailing the predicted changes in TD and GFM, respectively, by 2100 under three shared socioeconomic pathways: SSP1-2.6, SSP2-4.5, SSP3-7.0. (**C**) Latitudinal patterns of the projected changes in TD and GFM under the three future scenarios. Solid lines represent the mean changes across latitude, and shaded areas indicate the corresponding variability. Blue lines denote ΔGFM, and green lines denote ΔTD. Values shown in each panel represent the mean ± standard deviation of the projected changes.

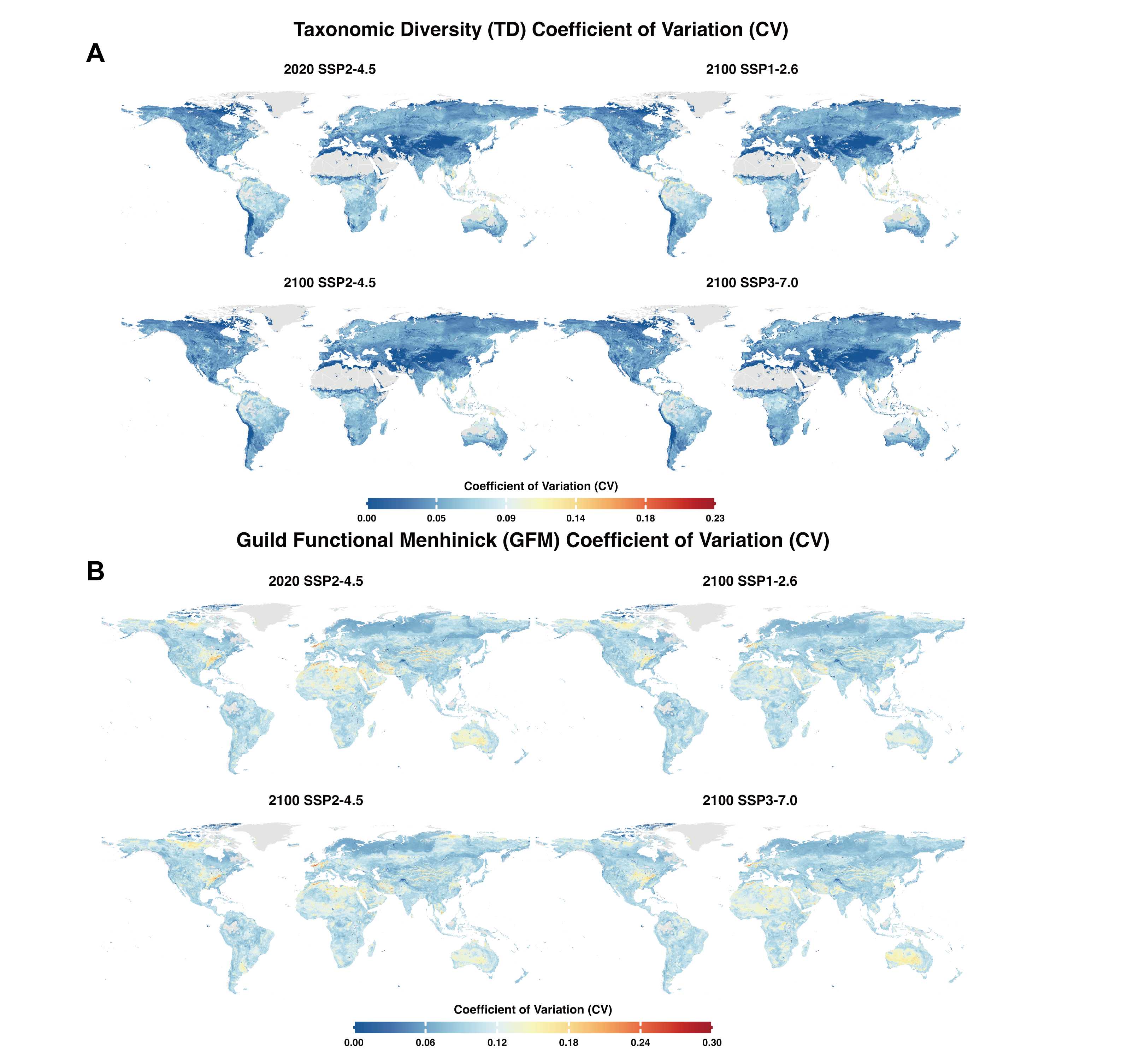

**Fig. S18** Spatial patterns of prediction uncertainty for TD and GFM based on the coefficient of variation. Global maps show the coefficient of variation of predicted TD and GFM under different temporal and climate scenarios. The left column shows TD uncertainty, and the right column shows GFM uncertainty. Rows represent 2100 under SSP126, 2100 under SSP245, 2100 under SSP370, and 2020 under SSP245, respectively. Color gradients indicate the coefficient of variation, with blue representing lower uncertainty and yellow to red representing higher uncertainty.

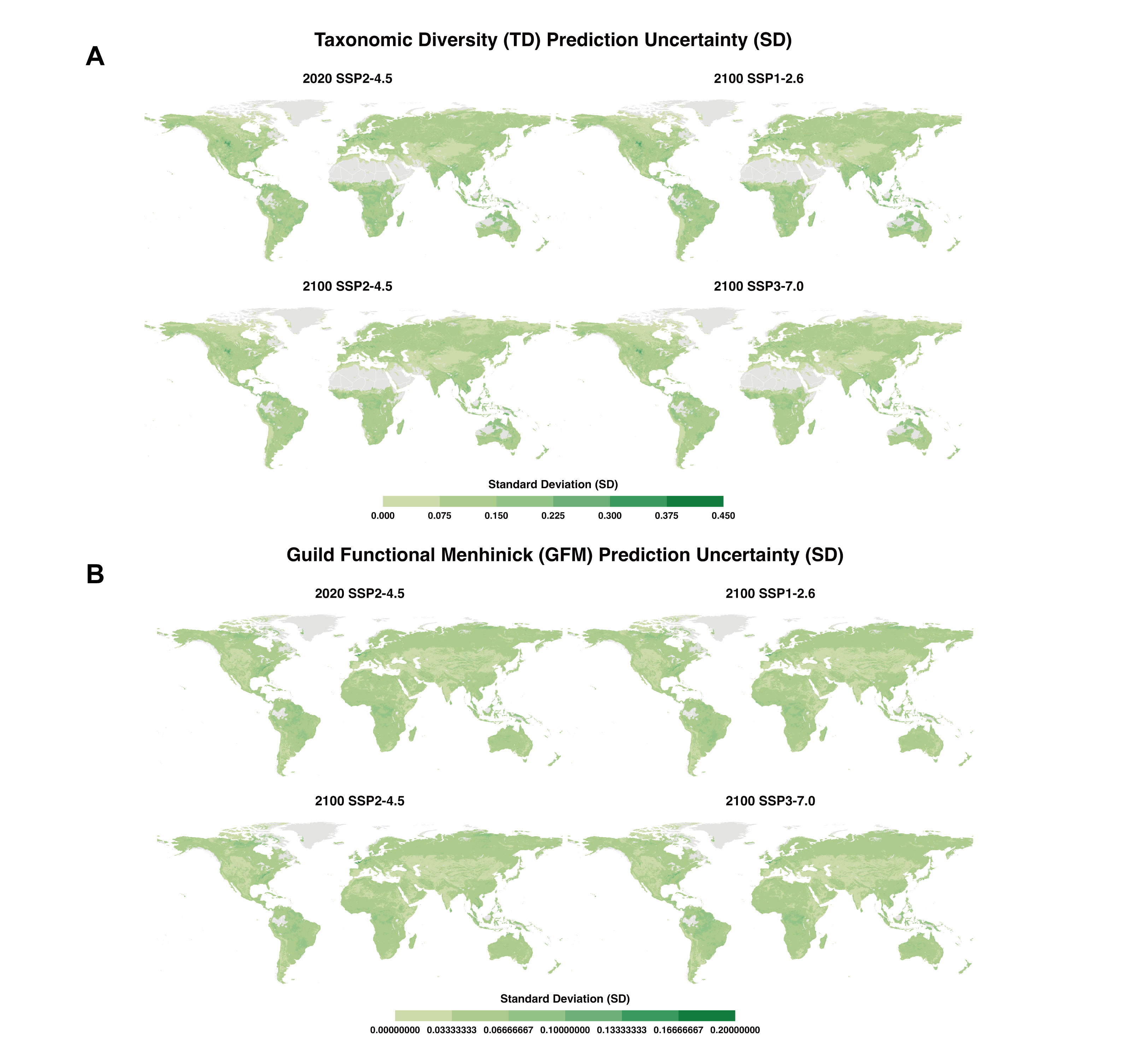

**Fig. S19** Spatial patterns of prediction uncertainty for TD and GFM based on standard deviation. Global maps show the standard deviation of predicted TD and GFM under different temporal and climate scenarios. The left column shows TD uncertainty, and the right column shows GFM uncertainty. Rows represent 2100 under SSP126, 2100 under SSP245, 2100 under SSP370, and 2020 under SSP245, respectively. Color gradients indicate the standard deviation of model predictions, with darker green representing lower uncertainty and lighter green representing higher uncertainty.

**Data S1. (separate file)**

Detailed information about the soil metagenomes used to reconstruct metagenome-assembled genomes (MAGs). The dataset includes sample identifiers, project details, and ecosystem information, along with the geographical coordinates (latitude and longitude) of each sample collection site. It also contains the number of genomes per sample, the number of paired sequences, and indicators of whether archaeal MAGs are present in the sample.

**Data S2. (separate file)**

The quality and taxonomy information of 3,800 soil archaeal genomes assessed by CheckM2. The dataset includes completeness and contamination values for each genome, along with taxonomic classifications, to assess the genomic integrity and classification of the soil archaeal genomes.

**Data S3. (separate file)**

The 5,350 non-redundant archaeal species clustered with representing 4,416 archaeal species-level clusters) archaeal genomes from GTDB (v214) based on 95% average nucleotide identity (ANI) and the newly identified 1,090 clusters of the current study.

**Data S4. (separate file)**

KEGG functional annotation was performed, identifying 3,919 KEGG Orthologies (KOs) of the representative soil archaeal MAGs, providing data on the functional gene content across these genomes.

**Data S5. (separate file)**

The key gene detection in metagenomic and prevalence in metatranscriptomic data.

**Data S6. (separate file)**

Information on 1,645 soil archaeal MAGs (CheckM2 completeness ≥80%, contamination <5%) with hierarchical clustering. The clustering is based on functional gene content and shows the relationships between the MAGs.

**Data S7. (separate file)**

Abundance matrix of 1,645 soil archaeal MAGs mapping to the soil metagenomic samples.

**Data S8. (separate file)**

KEGG pathway enrichment (KO count) for the five soil archaeal functional guilds. This dataset presents the abundance of KEGG pathways across the different functional guilds.

**Data S9. (separate file)**

The deviance explained (%) and FDR-adjusted significance (padj) from distance-based redundancy analyses (db-RDAs) and multiscale variance partitioning for the five archaeal guilds. This dataset quantifies the contribution of each environmental variable in shaping the soil archaeal assemblages and functional structure.

**Data S10. (separate file)**

Functional redundancy of the 1,645 soil archaeal MAGs. This dataset provides information on the overlap of functional roles within the MAGs, showing the functional redundancy across the soil archaeal community.

**Data S11. (separate file)**

The taxonomic diversity (TD) and functional guild diversity (GFM) of the global soil metagenomic samples used for biogeography.

**Data S12.**

Robustness tests for the negative relationship between soil archaeal taxonomic diversity and GFM after accounting for genome number

| Analysis | Model / relationship | Estimate | Statistic | P value | Model fit |
| --- | --- | --- | --- | --- | --- |
| Spearman correlation | Shannon.TD vs GFM | ρ = −0.695 | S = 464,216,040 | < 2.2 × 10⁻¹⁶ | — |
| Spearman correlation | Shannon.TD vs genome number | ρ = 0.925 | S = 20,443,398 | < 2.2 × 10⁻¹⁶ | — |
| Spearman correlation | GFM vs genome number | ρ = −0.686 | S = 461,763,927 | < 2.2 × 10⁻¹⁶ | — |
| Partial Spearman correlation | Shannon.TD vs GFM | partial ρ = −0.218 | t = −7.673 | 3.51 × 10⁻¹⁴ | — |
| Linear regression | GFM ~ Shannon.TD | β = −0.179 | t = −32.445 | 1.59 × 10⁻¹⁶⁵ | R² = 0.472; AIC = −599.967 |
| Multiple regression | GFM ~ Shannon.TD + genome number | β Shannon.TD = −0.216 | t = −25.871 | 3.32 × 10⁻¹¹⁷ | R² = 0.487; AIC = −632.056 |

**Note:** GFM represents the Guild functional Menhinick coefficient. Genome number was included as a covariate to test whether the negative relationship between Shannon taxonomic diversity and GFM was driven by sample-level genome number. P values for Spearman correlations were computed using asymptotic approximation because of tied ranks. These robustness analyses indicate that the negative relationship between soil archaeal taxonomic diversity and GFM was not simply driven by sample-level genome number. Shannon taxonomic diversity was strongly positively correlated with genome number (Spearman’s ρ = 0.925, P < 2.2 × 10⁻¹⁶), and GFM was negatively correlated with genome number (Spearman’s ρ = −0.686, P < 2.2 × 10⁻¹⁶), confirming that genome richness was associated with both variables. However, after controlling for genome number, Shannon taxonomic diversity remained significantly negatively associated with GFM (partial Spearman’s ρ = −0.218, P = 3.51 × 10⁻¹⁴). Consistently, multiple regression showed that Shannon taxonomic diversity retained a significant negative effect on GFM after genome number was included as a covariate (β = −0.216, P = 3.32 × 10⁻¹¹⁷). The model including genome number also showed improved fit compared with the univariate model (R² = 0.487, AIC = −632.056 vs. R² = 0.472, AIC = −599.967), indicating that genome number contributed to variation in GFM but did not explain away the negative taxonomic effect. Together, these results support that the observed negative association between soil archaeal taxonomic diversity and genome-number-standardized functional guild diversity is not an artefact of genome richness or index construction.

**Data S13. Empirical parameters of the unimodal relationship between soil archaeal taxonomic and functional diversity across ecosystems.** The table details the non-linear regression results utilizing the Ricker model, y =$a\cdot x\cdot e^{-b\cdot x}$($a>0,b>0)$, to evaluate the coupling of taxonomic diversity (x) and functional diversity (y) within seven global soil biomes. Provided are the complete equation texts, including goodness-of-fit metrics (R^2^ and p-values), alongside the extracted mathematical coefficients. These regression parameters establish the mechanistic basis for deriving the ecosystem-specific ecological threshold points utilized in the global projection models.

| Ecosystem | Eq_text | a | b | pval | R^2^ | Threshold_X (TD) | Threshold_Y (GFM) |
| --- | --- | --- | --- | --- | --- | --- | --- |
| Agricultural Land | $Y=5.17\cdot X\cdot e^{-1.73\cdot X}$ | 5.169291727 | 1.727293813 | 2.37E-05 | 0.636653055 | 0.578940301 | 1.100956964 |
| Artificial Surfaces | $Y=3.27\cdot X\cdot e^{-1.31\cdot X}$ | 3.266713129 | 1.307748643 | 0.004788849 | 0.535871874 | 0.76467294 | 0.918950753 |
| Forest | $Y=3.01\cdot X\cdot e^{-1.26\cdot X}$ | 3.008546214 | 1.260016416 | 0.000311306 | 0.394644154 | 0.793640454 | 0.878387206 |
| Grassland | $Y=2.11\cdot X\cdot e^{-1.03\cdot X}$ | 2.112010813 | 1.033488255 | 2.93E-08 | 0.940951434 | 0.967596869 | 0.751789247 |
| Paddy soil | $Y=1.32\cdot X\cdot e^{-0.76\cdot X}$ | 1.315738181 | 0.761679822 | 0.007981116 | 0.689040094 | 1.312887608 | 0.635480963 |
| Tundra | $Y=4.30\cdot X\cdot e^{-1.43\cdot X}$ | 4.299487716 | 1.43127028 | 0.056579246 | 0.805718886 | 0.698680056 | 1.105097451 |
| Wetland | $Y=2.24\cdot X\cdot e^{-1.00\cdot X}$ | 2.240401293 | 0.998567728 | 3.45E-05 | 0.085056292 | 1.001434327 | 0.825379744 |

**Data S14. (separate file)**

The procedure resulted in the selection of 22 non-collinear environmental predictors, which were used in subsequent analyses to assess environmental drivers of archaeal community variation.

**Data S15. (separate file)**

The deviance explained (%) and FDR-adjusted significance (padj) from distance-based redundancy analyses (db-RDAs) and multiscale variance partitioning for the taxonomic diversity (TD) and functional guild diversity (GFM).

**Data S16. (separate file)**

Cross-validation performance and residual spatial autocorrelation of the selected models used for Guild and TD/GFM cropland-scenario projections. Each row represents the final selected model for one endpoint. The table reports response type, model formulation, final environmental predictors, primary and spatially restricted validation methods, and associated performance statistics. For continuous abundance, TD and GFM models, performance is reported as the coefficient of determination (R²), root-mean-squarDATAe error (RMSE) and RMSE normalized to the observed response range (NRMSE_range). For detection/non-detection models of Guilds 1 and 3, performance is reported as the area under the receiver operating characteristic curve (AUC) and the true skill statistic (TSS). Spatial validation provides a conservative estimate of model transferability. Observed and expected Global Moran’s I values and randomization P values were calculated from final model residuals using eight-nearest-neighbour spatial weights.

**Data S17. (separate file)**

Sensitivity of the environmental extrapolation domain to ridge-Mahalanobis thresholds for archaeal guild, TD and GFM projection models. Environmental novelty was assessed in the standardized space of the final predictor set for each endpoint using ridge-regularized Mahalanobis distance ($\lambda$ = 0.001). Rows report empirical training-distance thresholds at the 90^th^, together with the theoretical 90% chi-squared reference threshold. The latter was converted to the corresponding square-root distance scale. For each endpoint and projection scenario, the table reports the threshold value, number of predictors, training observations, valid land pixels, and the number and proportion of pixels within the selected environmental domain. TD and GFM distances were calculated using the scenario-compatible predictor sets, including the scenario-specific cropland covariate. Thresholds were treated as sensitivity levels for environmental representativeness, not as formal significance tests.

**Data S18.**

Global area shift and habit-specific area shift of TD and GFM. Statistical summary of area-weighted changes in functional guild diversity (GFD) and taxonomic diversity (TD) across global terrestrial ecosystems and major habitats. Projections are based on comparisons between the present day and 2100 under three Shared Socioeconomic Pathways (SSP1-2.6, SSP2-4.5, and SSP3-7.0).

| Scenario | Habitat | GFD_Loss_Pct (%) | GFD_Gain_Pct (%) | GFD_Net_Pct (%) | TD_Loss_Pct (%) | TD_Gain_Pct (%) | TD_Net_Pct (%) |
| --- | --- | --- | --- | --- | --- | --- | --- |
| Delta_SSP126_vs_Present | Agricultural Land | 21.1 | 19.36 | -1.74 | 18.28 | 20.32 | 2.04 |
| Delta_SSP245_vs_Present | Agricultural Land | 38.77 | 22.68 | -16.09 | 23.77 | 30.33 | 6.56 |
| Delta_SSP370_vs_Present | Agricultural Land | 34.69 | 31.3 | -3.39 | 31.69 | 31.39 | -0.31 |
| Delta_SSP126_vs_Present | Artificial Surfaces | 16.96 | 13.05 | -3.92 | 13.1 | 16.97 | 3.87 |
| Delta_SSP245_vs_Present | Artificial Surfaces | 23.08 | 17.56 | -5.52 | 19.16 | 21.17 | 2.01 |
| Delta_SSP370_vs_Present | Artificial Surfaces | 21.4 | 27.16 | 5.75 | 27.62 | 21.8 | -5.82 |
| Delta_SSP126_vs_Present | Bare Land | 1.74 | 1.35 | -0.39 | 1.93 | 3.09 | 1.16 |
| Delta_SSP245_vs_Present | Bare Land | 1.7 | 2.03 | 0.33 | 3.87 | 2.17 | -1.7 |
| Delta_SSP370_vs_Present | Bare Land | 4.48 | 1.23 | -3.25 | 1.63 | 6.15 | 4.52 |
| Delta_SSP126_vs_Present | Forest | 6.32 | 4.3 | -2.02 | 3.85 | 6.08 | 2.24 |
| Delta_SSP245_vs_Present | Forest | 9.1 | 4.67 | -4.43 | 4.41 | 8.46 | 4.04 |
| Delta_SSP370_vs_Present | Forest | 8.98 | 6.32 | -2.65 | 5.92 | 8.81 | 2.89 |
| Delta_SSP126_vs_Present | Grassland | 9.74 | 6.98 | -2.76 | 6.26 | 9.53 | 3.27 |
| Delta_SSP245_vs_Present | Grassland | 16.28 | 7.81 | -8.47 | 7.81 | 14.63 | 6.82 |
| Delta_SSP370_vs_Present | Grassland | 14.33 | 9.71 | -4.63 | 9.97 | 13.42 | 3.45 |
| Delta_SSP126_vs_Present | Paddy soil | 15.49 | 9.66 | -5.83 | 9.74 | 15.44 | 5.7 |
| Delta_SSP245_vs_Present | Paddy soil | 24.53 | 9.19 | -15.33 | 9.99 | 21.58 | 11.59 |
| Delta_SSP370_vs_Present | Paddy soil | 23.23 | 11.95 | -11.28 | 11.61 | 23.01 | 11.4 |
| Delta_SSP126_vs_Present | Shrubland | 6.7 | 2.99 | -3.71 | 4.35 | 7.55 | 3.21 |
| Delta_SSP245_vs_Present | Shrubland | 15.45 | 2.06 | -13.39 | 3.44 | 16.14 | 12.7 |
| Delta_SSP370_vs_Present | Shrubland | 18.48 | 1.71 | -16.77 | 2.99 | 19.53 | 16.55 |
| Delta_SSP126_vs_Present | Tundra | 0.12 | 0.57 | 0.45 | 0.65 | 0.03 | -0.61 |
| Delta_SSP245_vs_Present | Tundra | 1.26 | 0.71 | -0.55 | 0.66 | 1.03 | 0.37 |
| Delta_SSP370_vs_Present | Tundra | 0.73 | 0.61 | -0.12 | 0.54 | 0.74 | 0.21 |
| Delta_SSP126_vs_Present | Wetland | 3.91 | 2.44 | -1.46 | 1.78 | 3.63 | 1.84 |
| Delta_SSP245_vs_Present | Wetland | 6.67 | 3.27 | -3.41 | 2.74 | 5.36 | 2.62 |
| Delta_SSP370_vs_Present | Wetland | 4.86 | 3.68 | -1.18 | 3.37 | 4.43 | 1.05 |
| Delta_SSP126_vs_Present | Global | 8.84 | 6.7 | -2.14 | 6.34 | 8.75 | 2.4 |
| Delta_SSP245_vs_Present | Global | 14.91 | 7.5 | -7.42 | 7.79 | 13.19 | 5.4 |
| Delta_SSP370_vs_Present | Global | 14.22 | 9.9 | -4.32 | 9.98 | 13.69 | 3.71 |

**Data S19.** Spatial variability of projected TD and GFM responses measured by the coefficient of variation. The table summarizes the coefficient of variation for TD and GFM under different SSP scenarios and time points. For each indicator–scenario combination, the minimum, mean, maximum and standard deviation of the coefficient of variation were calculated across all prediction grid cells. Higher coefficient of variation values indicate greater relative spatial heterogeneity, whereas lower values indicate more spatially uniform projected responses.

| Coefficient of variation | | | | | |
| --- | --- | --- | --- | --- | --- |
| Variable | **Scenario** | **Min** | **Mean** | **Max** | **Spatial_SD** |
| GFM | 2020 SSP2-4.5 | 0 | 0.1022 | 0.2992 | 0.0258 |
| GFM | 2100 SSP1-2.6 | 0 | 0.0997 | 0.2642 | 0.0225 |
| GFM | 2100 SSP2-4.5 | 0 | 0.1022 | 0.2988 | 0.0243 |
| GFM | 2100 SSP3-7.0 | 0 | 0.1016 | 0.2768 | 0.0233 |
| TD | 2020 SSP2-4.5 | 0 | 0.0482 | 0.1999 | 0.0233 |
| TD | 2100 SSP1-2.6 | 0 | 0.0473 | 0.2249 | 0.0235 |
| TD | 2100 SSP2-4.5 | 0 | 0.0446 | 0.2151 | 0.0218 |
| TD | 2100 SSP3-7.0 | 0 | 0.0429 | 0.2152 | 0.0229 |

**Data S20.** Spatial dispersion of guild-level and projected TD and GFM responses measured by standard deviation. The table reports the standard deviation of predicted values for the five archaeal functional guilds and for TD and GFM projections under different SSP scenarios and time points. For each indicator or scenario, the minimum, mean, maximum and standard deviation were calculated across all prediction grid cells. Higher values indicate stronger absolute spatial variation in predicted guild abundance or projected response intensity, whereas lower values indicate weaker spatial dispersion.

| Standard Deviation | | | | |
| --- | --- | --- | --- | --- |
| Indicator/Scenario | **Min** | **Mean** | **Max** | **SD** |
| GFM 2020 SSP2-4.5 | 0 | 0.0441 | 0.1829 | 0.0139 |
| GFM 2100 SSP1-2.6 | 0 | 0.0431 | 0.1796 | 0.0135 |
| GFM 2100 SSP2-4.5 | 0 | 0.0439 | 0.192 | 0.014 |
| GFM 2100 SSP3-7.0 | 0 | 0.0434 | 0.1876 | 0.0138 |
| TD 2020 SSP2-4.5 | 0 | 0.1065 | 0.4391 | 0.0472 |
| TD 2100 SSP1-2.6 | 0 | 0.1049 | 0.4499 | 0.0476 |
| TD 2100 SSP2-4.5 | 0 | 0.0985 | 0.3905 | 0.0436 |
| TD 2100 SSP3-7.0 | 0 | 0.0952 | 0.3978 | 0.0466 |
| Guild 1 | 0 | 0.0305 | 0.0866 | 0.0105 |
| Guild 2 | 0 | 0.0112 | 0.0186 | 0.0022 |
| Guild 3 | 0 | 0.1606 | 0.2523 | 0.0192 |
| Guild 4 | 0 | 0.0254 | 0.0752 | 0.0031 |
| Guild 5 | 0 | 0.0127 | 0.0233 | 0.0025 |
